# Engineering Human XIST-Derived RNA-RBP Architectures in Yeast Reveals Combinatorial Design Rules for RNA-Guided Repression

**DOI:** 10.64898/2026.12.19.775515

**Authors:** Shalley Sharma, Seong Hu Kim, Bryan Eusse, Megan Kratz, Sierra M. Simmerman, Alfredo Vidal Ceballos, Keriayn N. Smith, Aaron M. Johnson, Alisha N. Jones, Karmella A. Haynes

## Abstract

Long noncoding RNAs (lncRNAs) can organize chromatin-associated proteins to regulate gene expression, but how lncRNA sequence, architecture, and protein recruitment combine to encode regulatory activity remains poorly understood. Here, we describe the development of a two-component synthetic system in *Saccharomyces cerevisiae* to reconstruct these interactions in an orthogonal context, and couple them to yeast growth. Using a MS2 RNA/MCP protein system we first show that co-expression of a nascent MS2 transcript and an MCP-Sir2 histone deacetylase fusion is sufficient to induce *URA3* reporter gene silencing and growth delay, supporting a minimal model for lncRNA-mediated regulation. We then reconstructed regulatory features of human *XIST* by pairing synthetic repeat motif arrays with cognate RNA-binding proteins fused to Sir2. A-motif arrays containing eight repeats, consistent with the endogenous *XIST* repeat number, supported stronger growth delay than four or twelve motifs. Combinatorial screening, wherein we rearrange *XIST* repeat domains, results in altered silencing, suggesting that linear RNA architecture contributes to regulatory function. Together, these findings support a model in which epigenetic lncRNAs encode function through an ordered RNA architecture, providing principles for both understanding and engineering RNA-directed chromatin regulation.

## INTRODUCTION

Long noncoding RNAs (lncRNAs) play critical roles in the regulation of gene expression through coordinated recruitment of RNA-binding proteins (RBPs) and chromatin-modifying complexes^1^. A lncRNA transcribed at a specific genomic location can co-transcriptionally present sequences and structural motifs that recruit and scaffold chromatin-modifying and other regulatory proteins^2–4^. The resulting ribonucleoprotein complex can act *in cis* to regulate gene expression. For instance, cis-regulatory lncRNAs such as *Airn*, *Kcnq1ot1*, and *Meg3* regulate large genomic regions (∼10.0, ∼0.86, and ∼1.0 Mb respectively)^5^. A model example is *XIST*, which orchestrates X-chromosome inactivation by scaffolding multiple RBPs at the X-inactivation center (XIC), resulting in chromosome-wide transcriptional silencing across ∼170 Mb^6–9^.

*XIST* possesses an array of sequence domains including the A, B, C, D, E and F-Repeats, which each contain individual monomer units and facilitate interactions with over 80 RBPs^10,11^. The structures and functions of repeat regions A, B, and E have been extensively studied. The A repeat region, located at the 5’ end, consists of a 26-nucleotide motif that is repeated 8.5 times, with each separated by a uracil-rich linker. The A repeats interact with several proteins including SMRT/HDAC1 Associated Repressor Protein (SHARP) and RNA-binding protein 15 (RBM15)^11–19^. This domain is followed by the cytosine-rich B repeat region (a 6-nucleotide motif repeated 32 times), which is predicted to form a series of stem-loops and interact with hnRNPK (heterogeneous nuclear ribonucleoprotein K)^20^. The E repeat domain, located closer to the 3’ end of the RNA, contains 25 repeats of a 25-nucleotide C/U/G-rich motif, and interacts with several proteins including ELAV-like protein 1 (ELAVL1), Polypyrimidine tract-binding protein (PTBP1), TAR DNA binding protein (TARDBP, referred to throughout as TDP-43), and heterogeneous nuclear ribonucleoprotein U (HNRNPU)^19,21–23^. The functional contribution of these repeat domains to silencing follows their architectural arrangement: the A repeats are responsible for silencing initiation, the B repeats facilitate signal amplification, and the E repeats support RNA localization and retention. Though this has not been resolved, we hypothesize that the information carried by cis-regulatory chromatin-modulating lncRNAs such as *XIST* may depend on sequence composition and the order in which its component elements emerge, fold, and become available for protein recruitment during transcription, i.e. cotranscriptional function^24–26^ (**Fig. 1A**).

**Fig. 1.**
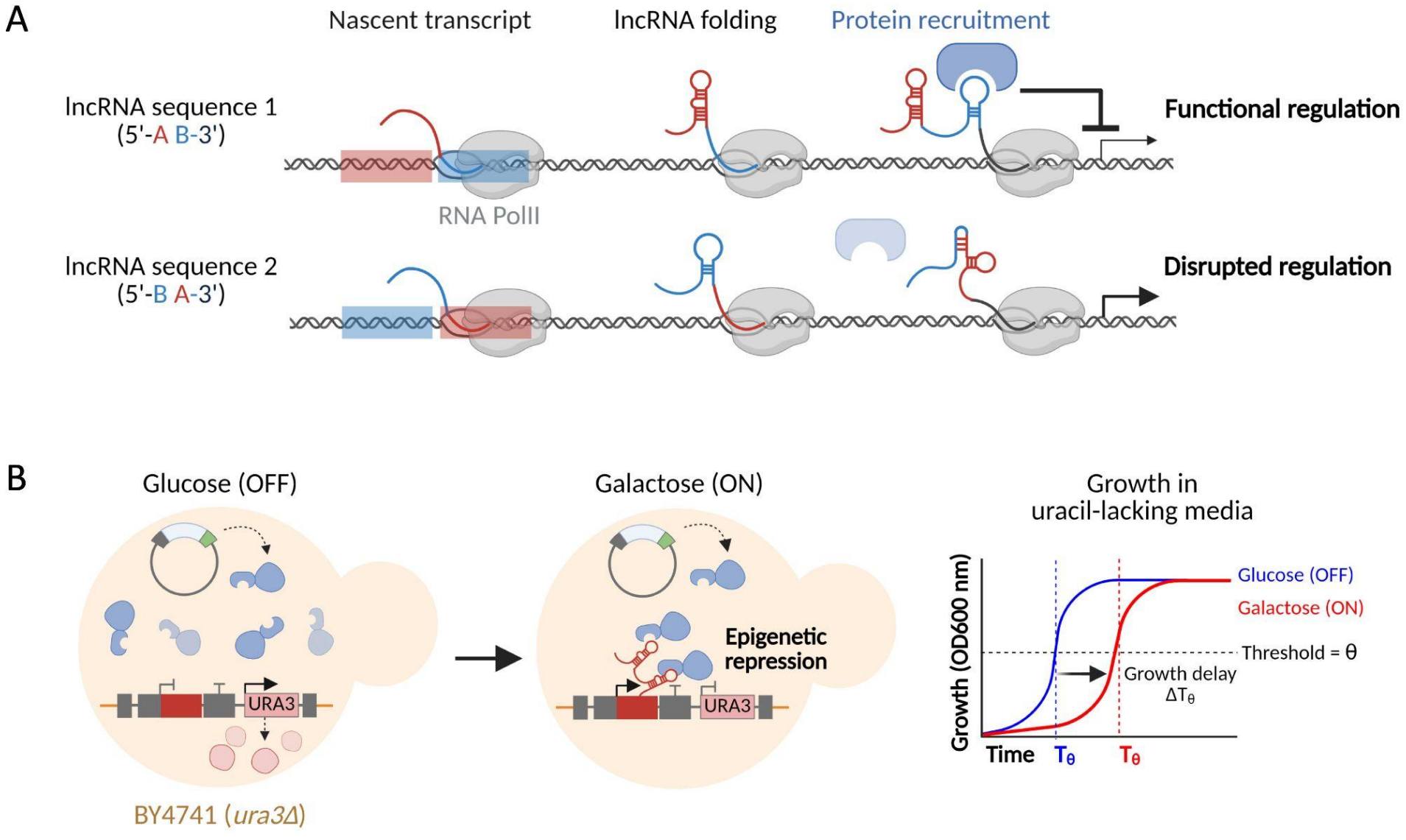
Model for cotranscriptional lncRNA regulatory activity and design of a two-component yeast system for RNA-guided chromatin silencing. (A) Alternative ordering of lncRNA sequence elements is proposed to produce distinct cotranscriptional folding states that support or disrupt RBP recruitment and functional regulation. (B) Schematic of the synthetic system in *S. cerevisiae.* In galactose, the locally transcribed lncRNA is expected to recruit Sir2, repress URA3, and delay growth on uracil-lacking medium relative to glucose conditions. Growth delay (*ΔT_θ_*) is the difference between the times to reach the optical density threshold *θ* in galactose and glucose.

In this study, we sought to determine how the organization of functional sequence motifs of *XIST* influences its regulatory activity. Individual RNA sequences and proteins associated with lncRNA-mediated epigenetic regulation have been extensively characterized by genetic dissection approaches in mammalian cells^27^, and molecular interaction assays *in vitro*.^15,20,22^ However, the complexity of endogenous systems, where multiple RNA-protein and protein-protein interactions, and chromatin-modifying activities occur, make it difficult to resolve the individual contributions of specific RNA-protein interactions.

Synthetic systems in heterologous non-mammalian hosts offer an opportunity to approach this problem by assembling, instead of perturbing, defined regulatory interactions. For instance, the yeast three-hybrid system uses an RNA expressed *in trans* and tethered to a reporter locus to detect specific RNA-protein interactions^28–30^. However, this configuration does not recapitulate the spatial and temporal coupling of RNA synthesis, folding, and protein recruitment that is possible at endogenous lncRNA regulatory loci. A synthetic system has not yet been established where the lncRNA is being transcribed at the locus it regulates.

Here, we establish the first synthetic platform in *Saccharomyces cerevisiae* for engineering and functionally dissecting epigenetic regulation through interactions of nascent transcripts and RBPs. In budding yeast, instances of chromatin-mediated repression that require a specific lncRNA are rare, relative to examples of transcriptional interference^31–36^. *S. cerevisiae* do not have homologs of SHARP/ SPEN, SMRT, or Polycomb proteins. Homologs of HNRNPK (Hek2) and ELAVL1 (Pub1) are present in yeast, though their propensity to bind RNA similar to their human protein counterparts is unknown^37,38^. Heterochromatin in budding yeast is formed via the action of the SIR complex, which consists of only three subunits (Sir2, Sir3, and Sir4^39–41^). Sir2 is sufficient for ectopic repression^42,43^. Because the gene repression machinery used by lncRNAs is absent in budding yeast, the core gene regulation process of this model organism provides a simple epigenetic slate for testing lncRNA-protein complex function.

In our system, synthetic lncRNAs are expressed under an inducible *GAL1* promoter and positioned adjacent to a constitutively expressed *URA3* reporter, enabling controllable observations of cis-acting silencing through growth phenotypes (**Fig. 1B**). Our design assumes that when the RNA is transcribed it retains proximity to the reporter, and recruits and concentrates nuclear RBP-Sir2 fusion proteins to silence *in cis*. We validated the system using the MS2 RNA/ MCP RBP recruitment system to demonstrate the silencing effects from Sir2 activity. We also curated a panel of human *XIST*-derived RNA/ RBP modules informed by computational modeling and prior literature, focusing on repeat-specific interactors. We used modular RNA-binding domains, primarily RNA recognition motifs, to isolate interaction specificity and enable systematic pairings within the synthetic framework. Data from 27 lncRNA architectures tested against 19 RBP-Sir2 fusion proteins showed that lncRNA-mediated silencing emerges from RNA sequence organization rather than strictly the presence or absence of individual repeat elements. Heterotypic assemblies exhibit enhanced functional output compared to homotypic constructs, and the contribution of individual repeats is strongly context-dependent. Distinct RBP domains display differential sensitivity to sequence array architecture, demonstrating that modular RNA-protein interactions encode tunable regulatory outcomes. By integrating computationally informed RNA design, programmable effector recruitment, and a growth-based reporter system, our approach provides a scalable platform for dissecting and engineering lncRNA-mediated regulation across eukaryotic systems.

## RESULTS

### Nascent RNA transcripts support RBP-Sir2-dependent silencing of a reporter gene in yeast

We used an auxotrophic reporter strategy to enable direct coupling of chromatin state to cellular fitness. The *S. cerevisiae BY4741* strain (*MATa his3Δ1 leu2Δ0 met15Δ0 ura3Δ0*) enables *URA3*-based growth phenotypes to serve as a quantitative and scalable readout of transcriptional silencing^44^. The protein-expressing component, KSY1, is an episomal vector that constitutively expresses a modular RNA-binding epigenetic silencer. KSY1 includes a constitutive *TEF1* promoter upstream of a modular open reading frame that encodes a RBP domain, the Sir2 histone deacetylase linked to a Myc epitope tag, and a P2A ribosomal-skipping sequence followed by eGFP (**Fig. 2A**). Expression of eGFP was verified by an increase in GFP signal relative to OD_600_ over time (**Fig. 2B**). The lncRNA-expressing component of the transgenic system, KSY2, is a chromosomally integrated reporter cassette consisting of a galactose-inducible promoter (*GAL1*), a cloning site for ncRNA-encoding sequences, and a CYC1 terminator (**Fig. 2C**). A *URA3* reporter positioned downstream of the lncRNA transcription unit provides a functional readout of local gene silencing. The *URA3* promoter was mutated to remove a *PstI* restriction site required for downstream cloning (**Supplementary Fig. S1**). The complete cassette was flanked by sequences homologous to the *HO* locus on chromosome IV and stably integrated into *BY4741* strain. Genomic integration of the lncRNA-containing KSY2 cassette was confirmed by PCR with primers that spanned the insert junction upstream of *GAL1* (**Fig. 2D, Supplementary Fig. S2A**). Functional expression of the *URA3* reporter was confirmed by growth on uracil-lacking medium, and inhibition of growth in the presence of 5-fluoroorotic acid (FOA) (**Fig. 2E, Supplementary Fig. S2B**).

**Fig. 2.**
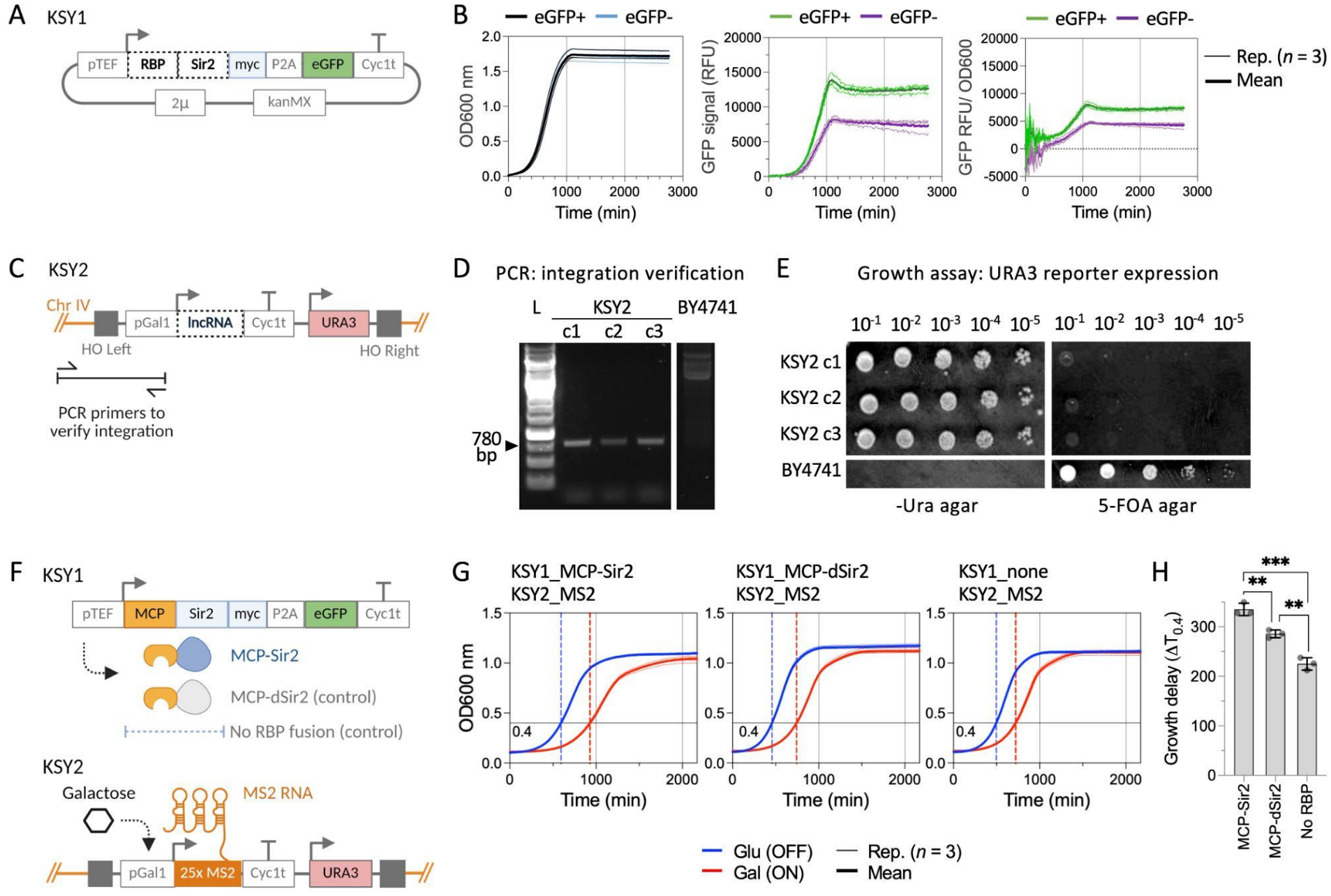
Cells carrying activated transgenes with MCP-Sir2 and MS2 RNA show delayed growth indicative of URA3 epigenetic repression. (A) Schematic of KSY1 for constitutive expression of a RBP-Sir2 fusion driven by the TEF1 promoter. (B) Culture medium background-subtracted growth (OD_600_), GFP fluorescence (RFU), and GFP/ mean OD_600_ over time in glucose for yeast carrying empty KSY1 with or without P2A-eGFP (eGFP+ or eGFP-) and an empty KSY2 cassette (no lncRNA insert). (C) Schematic of the genomically integrated KSY2 cassette with a Gal4 promoter for inducible lncRNA expression and a *URA3* reporter gene. (D) Verification of integration by PCR of genomic DNA for three independently isolated KSY2 clones (c1 -c3) and parental BY4741 (negative control) grown in glucose. (E) URA3 reporter function was assessed by spotting serial dilutions of the same clones and parental BY4741 on uracil-lacking (-Ura) and 5-fluoroorotic acid (5-FOA) agar. URA3 promoter modification and data from additional clones are provided in **Supplementary Figs. S1** and **S2**. (F) Schematic showing introduction of MCP-Sir2 into KSY1 and 25x MS2 into KSY2 to test Sir2 recruitment via protein-nascent RNA interactions. (G) Growth curves on uracil-lacking medium under non-inducing (Glu OFF) and inducing (Gal ON) conditions for strains carrying the MS2 cassette and MCP-Sir2, MCP-dSir2, or no RBP fusion. Vertical dashed lines, mean time to reach OD_600_ = 0.4; Rep., 3 replicates per condition. (D) Growth delay (*ΔT_0.4_*), calculated by subtracting the mean Glu *T_0.4_* for each strain from each of its individual Gal *T_0.4_* values. Bars, mean ± SD; dots, technical replicates (n = 3). Pairwise comparisons used two-tailed unpaired t tests: *p* ≤ 0.01 (**); *p* ≤ 0.001 (***). Sequences for Sir2 and dSir2 are provided in **Appendix 1**. The sequence of 25x MS2 is provided in **Appendix 2**.

To test the platform for RNA-guided chromatin regulation, we used the bacteriophage MS2 hairpin array and the MS2 coat protein (MCP) (**Fig. 2F**), a specific RNA-protein interaction pair that has been extensively validated as a benchmark for several applications^45–48^. To confirm that any observed repression arises specifically from histone deacetylase activity rather than steric hindrance, we compared MCP-Sir2 with a catalytically inactive mutant MCP-deadSir2 (dSir2) as well as an empty KSY1 cassette lacking the RBP fusion.Co-expressing the MS2 lncRNA with MCP-Sir2 produced a marked, galactose-induced growth delay, reflecting effective transcriptional repression at the adjacent *URA3* reporter. In contrast, cells expressing the catalytically dead MCP-dSir2 or carrying the empty cassette showed a significantly smaller growth delay and a smaller difference between inducing (Gal, ON) and non-inducing states (Glu, OFF) (**Fig. 2G, H**). Comparison between MCP-dSir2 and the no-RBP effector control suggests that the inactive fusion (MCP-dSir2) induces a partial growth delay. This residual effect might arise from the recruitment of the Sir4 and Sir3 components, which can be recruited to chromatin even when Sir2 is catalytically inactive^49^, and together may offer a limited range of repression, even in the absence of deacetylation by Sir2. Overall, these results confirm that the system is functional and that the observed *URA3* repression depends largely on active Sir2 catalytic activity.

### Cis-regulatory silencing by *XIST* Region A motifs is sensitive to array copy number and RRM protein identity

Next we used the yeast platform to test *XIST* lncRNA-mediated co-transcriptional recruitment of RBPs using components derived from the mammalian X-inactivation system. Previous studies indicate that full chromosome silencing and condensation requires contributions from multiple *XIST* domains, while A-repeats alone can repress nearby loci^50,51^. To this end, we initially focused on the A-repeats and two of its cognate RBPs, SHARP and RBM15. Both proteins contain conserved RRM domains that facilitate binding with RNA^13,15,52^.

We built synthetic lncRNAs carrying tandem arrays of four (A), eight (AA), or twelve copies (AAA) of a 46 nt *XIST* A-motif consensus that was identified and characterized in a previous study of ectopic silencing in a human differentiated fibroblast cell line.^50^ We paired these arrays with Sir2 fusions containing RRM domains from SHARP and RBM15 (**Fig. 3A**). The growth curves showed the most pronounced galactose-induced growth delay for strains expressing the AA lncRNA array and RBM15 RRM3-Sir2 (**Fig. 3B**). Cells expressing SHARP RRM3 with the AA lncRNA failed to cross the OD_600_ = 0.4 threshold following galactose induction (**Fig. 3C**), suggesting complete *URA3* suppression or additional toxicity from this fusion protein. We also observed that expression of either the synthetic lncRNA or the RBP-Sir2 fusion alone delayed growth (**Fig. 3B**). To distinguish the silencing contributions of individual components from those of their combinations, we calculated growth-delay interaction contrasts (*I_0.4_*), defined as the difference between the observed growth delay and the expected growth delay under an additive model based on the corresponding single-component controls and the strain lacking both components (see Methods). Positive and negative interaction contrasts indicate growth delays greater and less than the additive expectation, respectively.

**Fig. 3.**
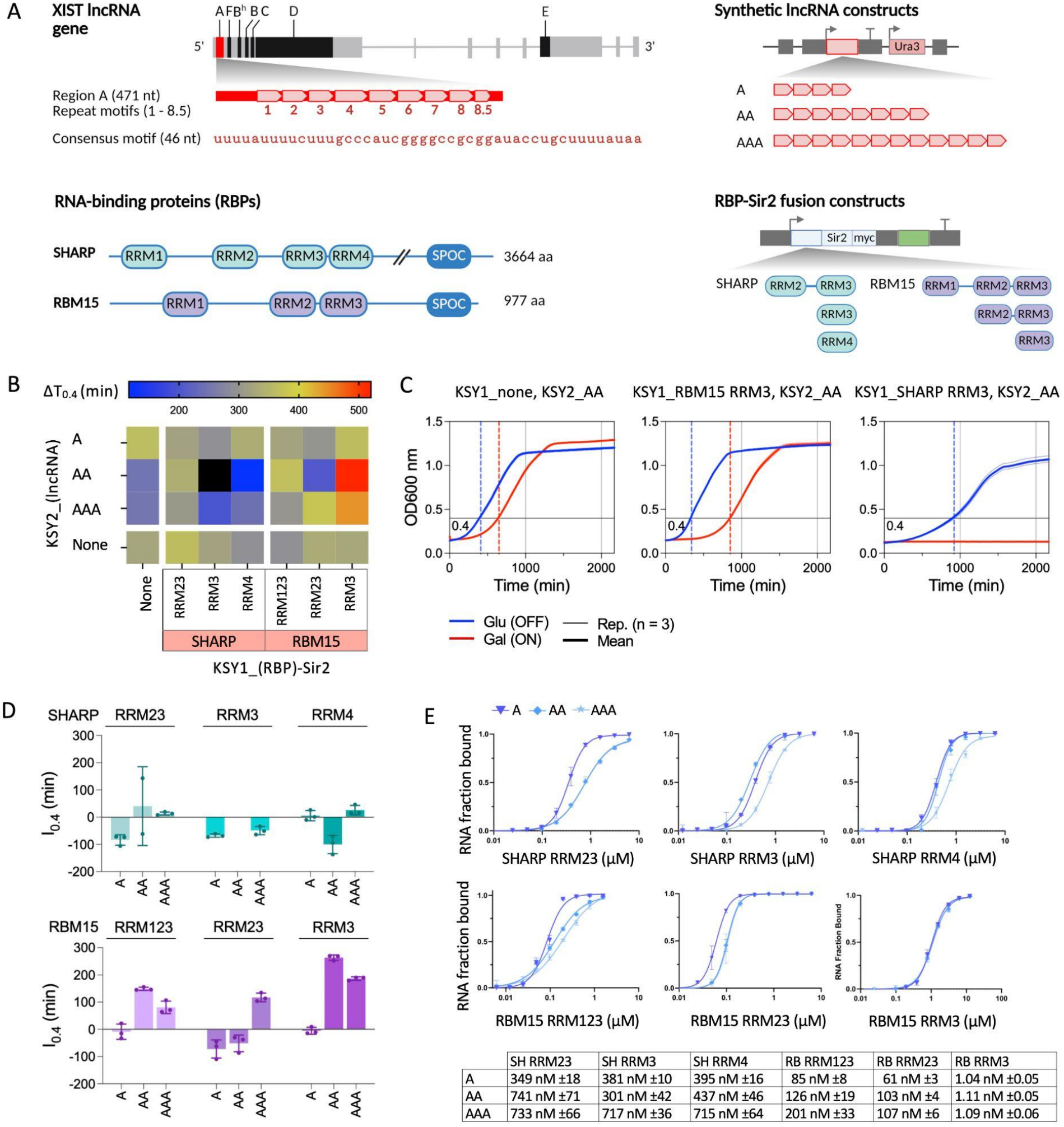
Yeast expressing synthetic *XIST* Repeat A (RepA) lncRNA and RBP-Sir2 components show a repressed URA3 growth phenotype. (A) The location and organization of Region A within *XIST* are shown together with the 46 nt A-motif consensus sequence. Reported annotations^53^ were mapped to the sequence from NCBI GenBank accession M97168.1. Schematic (right) shows the synthetic lncRNA constructs, where “A” represents a block of 4 tandem 46 nt motifs (see **Appendix 2**). The bottom panel shows the domain architecture of the RepA binding proteins SHARP and RBM15, highlighting the RRM domains used in this study for RBP-Sir2 fusions. (B) Heatmap summarizing the growth delay across the A-motif architectures and RBP-Sir2 variants. Black denotes a galactose culture that did not reach OD_600_ = 0.4 during the assay period. (C) Representative growth curves (OD600 versus time) for cells expressing the AA lncRNA alone, or with RBM15 RRM3-Sir2, under inducing (galactose) or non-inducing (glucose) conditions. Dashed vertical lines mark the time at which each culture reached OD600 = 0.4. (D) Interaction contrast (*I_0.4_*) for the two-component strains on panel B. (E) Fitted plots summarizing the binding affinity (K_d_) for the SHARP (SH) and RBM15 (RB) RRM constructs with A, AA, and AAA (from filter dot blot assays). Experiments were run in triplicate. Underlying data are presented in **Supplementary Fig. S4**.

To determine the contribution of A-motif array length, we compared growth delays in strains expressing A, AA, and AAA in the presence of each RBP-Sir2 fusion. For RBM15 RRM3 and RRM123 the interaction contrast increased from 4 to 8 copies of the motif, but was slightly diminished with an increase from 8 to 12 (**Fig. 3D**). In agreement with suppressed growth, RT-qPCR showed decreased *URA3* transcript levels in galactose-treated RBM15 RRM123-Sir2 cells (**Supplelementary Fig. S3**). These results prompted us to determine if array length impacted protein-RNA binding. Filter dot blot binding assays with *in vitro* transcribed lncRNA and recombinantly expressed proteins reveal that increasing RNA length from A to AA results in decreased binding affinity for the majority of the RRM constructs (**Fig. 3E**). The binding plateaus or decreases for AAA constructs, suggesting that weaker binding might underlie diminished *URA3* repression in cells. These results suggest that tandem A-motifs have an optimal limit of 8, and that function is diminished as the array is increased. Notably, the human and mouse *XIST* A repeats contain 8.5 and 7.5 A repeat motif sequences, respectively, matching this synthetic motif. This result demonstrates how relationships between lncRNA sequence, structure and evolutionary conservation can be functionally interrogated in our system.

### Screen of a combinatorial library of synthetic lncRNAs and RBP-Sir2 fusions

Next, we sought to investigate the RBP-recruitment activity of isolated repeat motifs from *XIST* Regions B and E, for which modular motifs have not yet been tested in the same fashion as A consensus motifs. To identify candidate motifs, we combined a search for recurring RNA sequences with computational predictions of RBP binding (**Fig. 4A**). We used MEME Suite^54^ to search for recurring motifs in *XIST* Regions B (119 nt) and E (1,490 nt). We also used a prediction approach^55^ derived from BERT-RBP^56^, a machine learning model for predicting RNA-protein binding, to generate predicted RBP-binding profiles across the human *XIST* transcript. BERT-RBP models for 154 RBPs were fine-tuned on ENCODE eCLIP-seq data, with 101-nt sequences centered on eCLIP peaks as positive examples and sequences sampled outside peaks on the same transcripts as negative examples, and a sliding-window method to enable predictions along the entire length of an RNA sequence^55^. Among the RBPs of interest, *XIST* binding predictions were available for RBM15, HNRNPK, TDP-43, HNRNPU, and PTBP1.

**Fig. 4.**
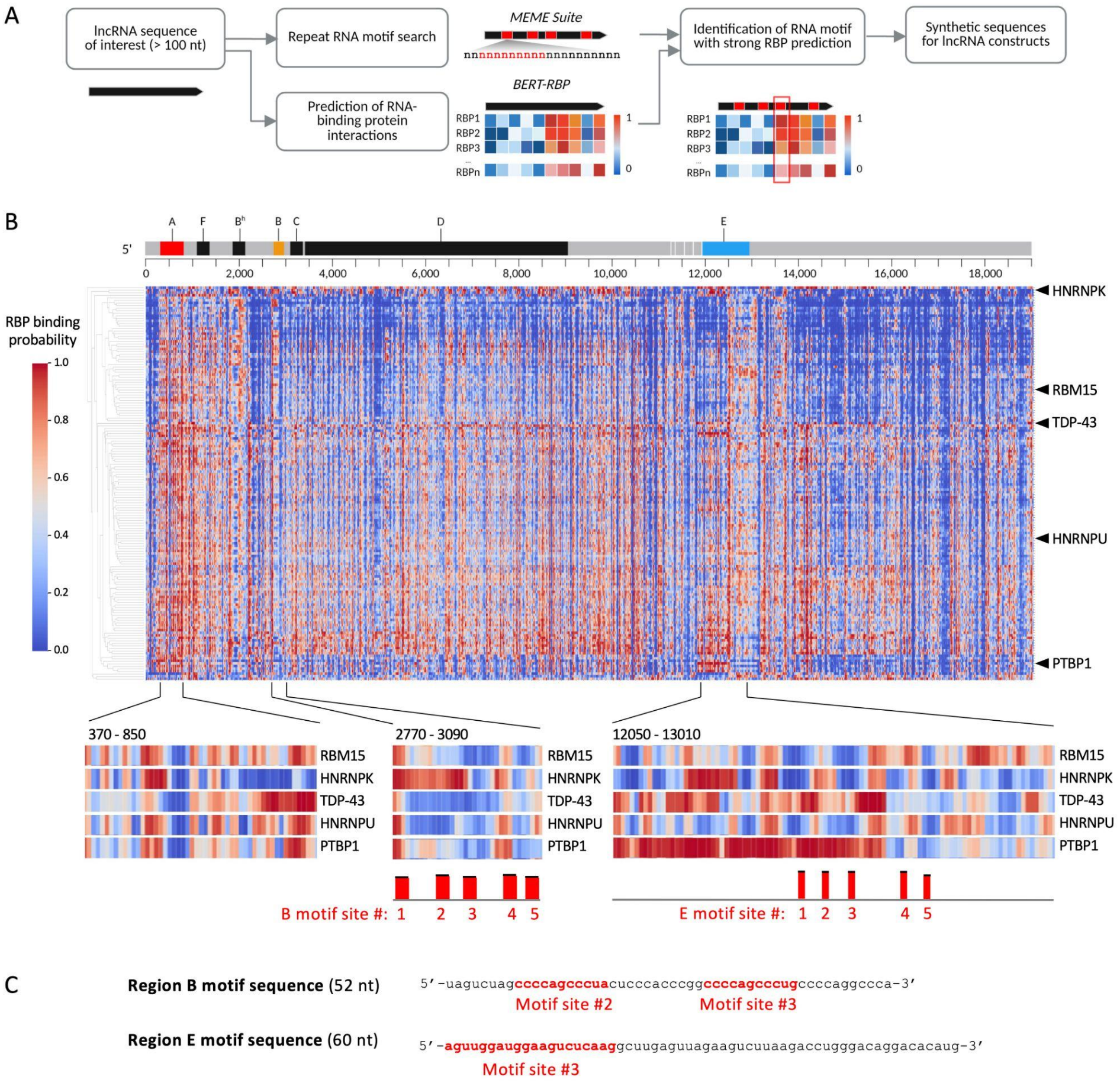
Computational identification of candidate functional lncRNA modules. (A) Schematic of the computational pipeline for identifying candidate RNA modules from lncRNA sequences. Repeated sequence motifs identified using MEME Suite^54^ are compared with RBP interaction probabilities predicted using BERT-RBP-based models^55,56^. (B) Predicted RBP-binding probability heatmaps for human transcript *XIST-204* (Ensembl ENST00000429829). Rows represent RBPs, and columns represent sequence positions. Areas for Regions A, B, and E are enlarged, showing rows for select RBPs. Red boxes indicate positions of repeat motifs identified with MEME. (C) Sequences used to construct synthetic lncRNA arrays.

To identify repeat motifs that might support selective recruitment of RBPs associated with *XIST* Regions B and E, we compared the positions of recurring motifs with the predicted binding profiles (**Fig. 4B**). Region B contained five C-rich repeat motifs, where the second and third motifs overlapped with RBP binding prediction scores that were higher for B-associated HNRNPK than other proteins from our panel. In Region E, we identified five motifs where motif 3 (20 nt) overlapped with the highest scores for two E-associated proteins, TDP-43 and PTBP1. The adjacent 40 nt sequence overlapped with high scores for HNRNPU. These candidate sequences were used to design Golden Gate modules for a new panel of synthetic lncRNA arrays (**Fig. 4C**).

Using the new *XIST* motifs derived from Regions B and E and the consensus motif derived from Region A (**Fig. 3**), we assembled a panel of 27 KSY2 lncRNA plasmids, where 4x array blocks (**Appendix 2**) were used to build 12x higher order arrays^57^. To allow comparison across roughly equivalent lengths, we included only 12x arrays in this experiment. We also expanded our panel of KSY1 RBP-Sir2 fusion-expressing plasmids to include additional lncRNA binding domains from proteins associated with binding A-repeat (SHARP and RBM15), B-repeat (HNRNPK), and E-repeat (ELAVL1, PTBP1, HNRNPU, and TDP-43) regions (**Supplementary Table S4**).

To validate our quantitative measure of growth delay for this large combinatorial screen, we evaluated threshold-crossing completeness and replicate variability across OD600 thresholds ranging from 0.2 to 0.8 using strains expressing either RBP-Sir2 fusions or synthetic lncRNA arrays alone (**Supplementary Figs. S5A - B**, **S6A - B**). We selected OD600 = 0.4 to balance measurement completeness and reproducibility. To characterize growth effects independently of threshold crossing, we calculated the area under the OD600 growth curves (AUC). In the absence of synthetic lncRNA arrays, expression of the ELAVL1 fusion severely impaired growth, while expression of TDP-43 RRM1 resulted in substantial carbon-source-dependent growth inhibition (**Supplementary Fig. S5C - D**). Both fusions were thus excluded from subsequent analyses. Synthetic lncRNA arrays also exhibited architecture-dependent growth effects in the absence of RBP-Sir2 fusions, most notably BAB, which exhibited greater cumulative growth in galactose than in glucose, and EBB, which severely impaired growth in galactose (**Supplementary Fig. S6C - D**).

To distinguish growth effects associated with lncRNA-RBP-Sir2 combinations from those associated with the individual components, we calculated growth-delay interaction contrasts (*I_0.4_*) (**Fig. 5A**). Interaction contrasts could not be determined for combinations lacking a numerical *ΔT_0.4_* value for any of the strains. Homotypic lncRNA arrays consisting solely of A, B, or E motifs (Group 1) allowed us to assess the functional specificity of individual motif types in isolation (**Fig. 5A**). Low interaction contrasts for AAA and the SHARP and RBM15 RBPs from the earlier focused panel (**Fig. 3**) were generally consistent with the previous experiment.

**Fig. 5.**
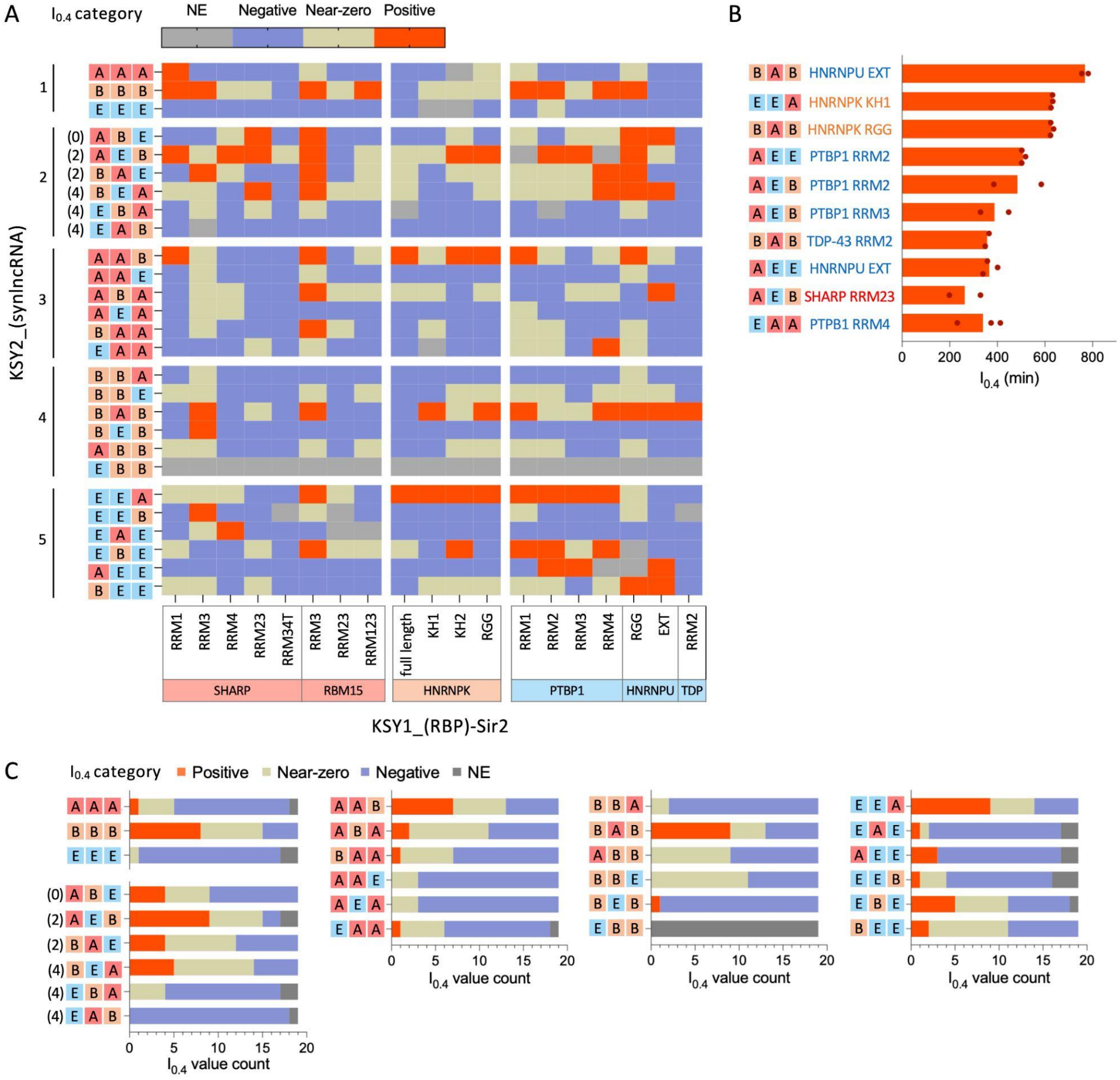
Sequence composition and organization influence functional interactions between synthetic lncRNA arrays and RBP-Sir2 fusions. (A) Pairwise grid of growth-delay interaction contrast (*I*_0.4_) categories for 27 synthetic lncRNA architectures (KSY2, rows) against 19 RBP-Sir2 fusions (KSY1, columns). TDP = TDP-43. 4x motif blocks and RBP families are color-coded according to motif origin and expected *XIST* regional binding preferences: A (red), B (orange), and E (blue) repeat regions. Synthetic lncRNA architectures are organized into five groups: homotypic (1), balanced heterotypic (2), A-dominant (3), B-dominant (4), and E-dominant (5) arrays. For Group 2, numbers in parentheses indicate the block-level Spearman’s foothold distance^58^ relative to ABE. Interaction contrasts were calculated as described in Methods. Grey cells indicate combinations for which an interaction contrast could not be calculated. Underlying *I_0.4_* values are presented as a graded heatmap in **Supplementary Fig. S7**. (B) The ten synthetic lncRNA/RBP-Sir2 combinations exhibiting the largest positive interaction contrasts. RBP domain labels are color-coded according to the regional associations indicated in A. (C) Frequency distributions of positive (*I*_0.4_ > 50 min), near-zero (-50 min ≤ *I*_0.4_ ≤ 50 min), negative (*I*_0.4_ < -50 min), and non-evaluable (NE) interaction contrasts for each synthetic lncRNA architecture.

SHARP RRM1 was the only RBP that generated a positive *I_0.4_* value suggesting that AAA can recruit a specific SHARP domain preferentially over RBPs associated with B and E sequences. Array BBB revealed a surprising result; neutral and negative *I_0.4_* values were observed with domains from HNRNPK, whereas positive *I_0.4_* values were observed for RBM15, SHARP, PTBP1, and HNRNPU fusion constructs, suggesting potential interactions. RBM15 binding sites have been reported to occur along the length of *XIST*^18^. *In vitro* binding assays reveal the B repeats interact with nanomolar affinity with PTBP1 and HNRNPU (**Supplementary Fig. S4**). EEE interaction contrasts were near zero or negative. Overall, the expected binding preferences of the parental RBPs did not consistently predict activity with homotypic arrays.

We observed greater frequencies and magnitudes of positive *I_0.4_* values for arrays that contained combinations of A, B, and E motifs (Groups 2 - 5). The top ten *I_0.4_* values were observed exclusively within these heterotypic arrays, and RBPs associated with *XIST* region E dominated this subset (**Fig. 5B**). Among balanced heterotypic arrays containing equivalent numbers of A, B, and E motifs (Group 2), both the frequency and magnitude of positive interaction contrasts varied with motif block order (**Fig. 5A, C**). ABE reflects the order of motifs in evolutionarily conserved, full-length *XIST*. Switching the positions of blocks E and B (AEB) maintained consistent interaction contrasts with A-associated SHARP, RBM15, HNRNPU RBPs, and gained positive contrasts with six additional proteins, including A-, B-, and E-associated RBPs. AEB showed one of the highest frequencies of positive values (9 of 17) amongst the heterotypic arrays (**Fig. 5C**), and yielded large positive contrasts with PTBP1 RRM2 (*I_0.4_* = 464.5), PTBP1 RRM3 (435.3), and SHARP RRM23 (348.6) (**Fig. 5A, B**)^59^. Placing the B block in the first position (BAE and BEA) maintained interaction contrasts with RBM15 and HNRNPU, and gained an interaction with a PTPB1 domain. Positive contrasts were absent for EBA and EAB, which had high Spearman’s footrule distances^58^ from ABE. These results suggest that the linear organization of repeat motifs influences both the specificity and magnitude of functional interactions with RBPs.

We next asked how the arrangement of the predominant motif influenced functional activity in heterotypic arrays containing each motif type at a 2:1 ratio (Groups 3 - 5). For each motif composition, we compared arrays in which the predominant motif occupied a single contiguous block at either end with arrays in which it occupied two blocks flanking the minority motif. Among A-dominant arrays (Group 3), positive contrasts were more frequent with B motifs than with E motifs. In the A/B series, the frequency of positive contrasts declined from AAB to ABA to BAA as the predominant A motifs shifted from a contiguous 5′ block to a split arrangement and then to a contiguous 3′ block (**Fig. 5C**). For B-dominant arrays (Group 4), the split arrangement BAB yielded larger positive contrasts with HNRNPU EXT and HNRNPK RGG than either BBA or ABB (**Fig. 5A, B**). In the E-dominant arrays (Group 5), introducing A or B motifs yielded positive contrasts that were absent from the homotypic EEE array (**Fig. 5C**). The domains that produced large positive contrasts also varied with the arrangement of the E motifs. EEA yielded a large positive contrast with HNRNPK KH1, whereas AEE yielded large positive contrasts with PTBP1 RRM2, PTBP1 RRM3, and HNRNPU EXT (**Fig. 5A, B**). Overall, a contiguous arrangement of the predominant motif at the 5′ end appeared to favor positive interaction contrasts in A- and E-dominant lncRNA arrays, whereas a split arrangement flanking the minority motif favored positive contrasts in B-dominant arrays.

### Cytotoxic burden of the KSY1 plasmid is mitigated by a re-engineered backbone and removal of P2A-GFP

Our original design of KSY1 uses a high-copy G418-selectable backbone for strong expression of the RBP-Sir2 fusion protein to support silencing, and bicistronic expression of eGFP to track protein levels over time in live cells. However, the pronounced variance in growth associated with some of the KSY1 protein-expressing plasmids (**Supplementary Fig. S3**) suggests there are limitations to the design that could be improved. We first investigated whether additional sources of growth suppression might contribute to *URA3* silencing. We examined the relative growth of galactose-induced cultures that expressed the MCP-Sir2 fusion from KSY1 in the absence of synthetic lncRNA. Growth was delayed for KSY1_MCP-Sir2/ KSY2_none (*T_0.4_* = 498.6 min) compared to KSY1_MCP-Sir2/ KSY2_MS2 (*T_0.4_* = 369.3) (**Fig. 6A**, top). Consistent with our observations for the *XIST*-associated RBP fusions, MCP-Sir2 alone was sufficient for measurable growth delay.

**Fig. 6.**
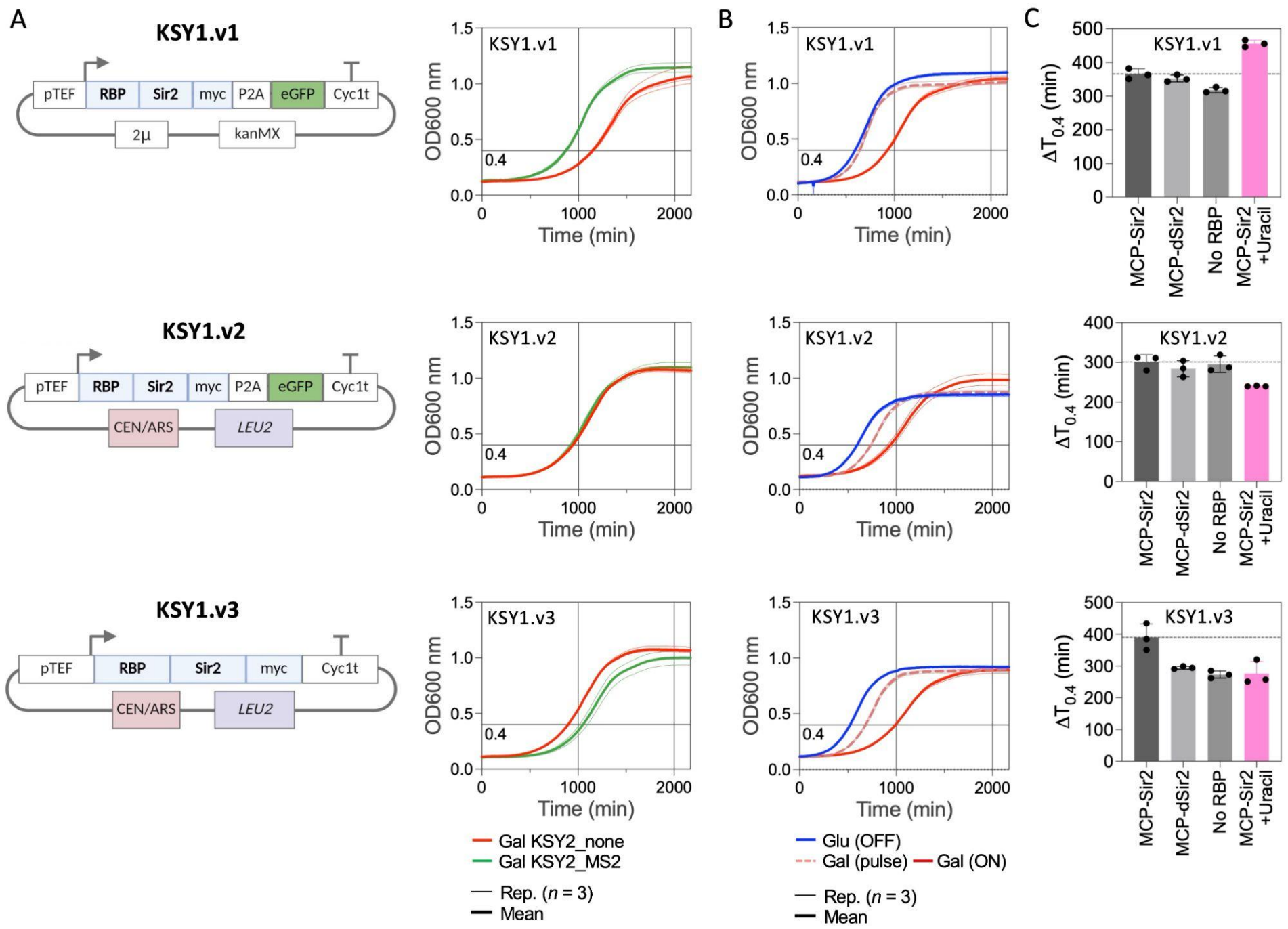
Comparisons of galactose response for the original and modified KSY1 systems. (A) Left: architecture of each KSY1 effector plasmid. KSY1.v1 carries a 2μ origin, kanMX marker and an RBP-Sir2-myc-P2A-eGFP cassette expressed from the TEF1 promoter. KSY1.v2 replaces the 2μ/kanMX backbone with CEN/ARS and LEU2 while retaining P2A-eGFP. KSY1.v3 retains the CEN/ARS-LEU2 backbone but lacks the P2A-eGFP tag. Right: growth curves (OD_600_ versus time) in galactose for KSY2_MS2 and KSY2_none strains expressing MCP-Sir2 from the corresponding KSY1 version. (B) Growth curves for KSY2_MS2 strains carrying KSY1.v1, KSY1.v2 or KSY1.v3 with MCP-Sir2 under glucose (Glu OFF), continuous galactose (Gal ON), or after a 48 h galactose pre-induction and wash-out (Gal pulse). (C) Growth delay (ΔT_0.4_), calculated as the difference in time required to reach OD_600_ = 0.4 in galactose versus glucose, for MCP-Sir2, controls MCP-dSir2 and no-RBP, and MCP-Sir2 cultures grown in uracil-supplemented medium. The dotted line marks the MCP-Sir2 mean value in each plot. Bars show mean ± SD for three individual replicate measurements (dots).

To remove this effect and allow clearer observation of lncRNA’s contribution to transcriptional repression of the *URA3* reporter, we considered three possible sources of cellular burden: (i) the high copy-number 2μ origin, (ii) antibiotic selection with G418, and (iii) bicistronic expression of the fusion protein with GFP (via P2A-GFP)^60–63^. We redesigned KSY1 version 1 (KSY1.v1) such that the 2μ origin and kanMX marker were replaced by a low-copy *CEN/ARS* origin and *LEU2* marker (version 2, KSY1.v2). This modification appeared to remove growth delay in the absence of MS2 RNA, but failed to show growth suppression for MCP-Sir2 compared to the No RBP control (**Fig. 6A**, middle). This result suggested suboptimal Sir2 activity, perhaps due to lower protein levels and incomplete cleavage of P2A-GFP^64,65^. Therefore, we generated KSY1 version 3 (KSY1.v3) in which P2A-GFP was removed. Cells carrying KSY1.v3_MCP-Sir2 showed an RBP fusion-dependent growth delay (**Fig. 6A**, bottom), consistent with the expected behavior of the system.

Next, we compared the glucose-galactose switch responses of strains carrying KSY1.v1, v2, or v3 with KSY2_MS2 under three induction conditions, glucose (OFF), a 48h galactose pre-induction followed by removal of continuous galactose exposure (Gal pulse), and continuous galactose induction (Gal ON) (**Fig. 6B**). KSY1.v3 showed the clearest separation between the three induction conditions, with growth delay increasing from Glu OFF, to Gal pulse, to Gal ON. The phenotype following galactose pre-induction (Gal pulse) is consistent with persistence of a Sir2-induced epigenetic state^66^ after withdrawal of continuous GAL1-driven lncRNA transcription. Finally, to determine the contribution of *URA3* silencing to the growth delay phenotype in each system, we attempted to rescue growth with uracil-supplemented medium and looked for growth delay values similar to negative controls with MCP-dSir2 or no fusion protein. KSY1.v3 showed the greatest difference between MCP-Sir2 without or with uracil (**Fig. 6C**). This result suggests that in this context, growth differences can be attributed primarily to the expression state of *URA3*. We therefore used KSY1.v3 for subsequent focused characterization of *XIST* components.

### Functional evaluation of *XIST* derived RNA-RBP interactions in the KSY1.v3 expression system

We asked if the less cytotoxic KSY1.v3 system could reproduce the interaction contrasts we had observed using the KSY1.v1 system for a select panel of the lncRNA arrays and RBP-Sir2 fusions. First, to determine whether the switch in the carbon source shows a growth delay, we measured growth of KSY1.v3-transformed cells expressing each component, fusion proteins or lncRNA, separately. The differences in cumulative growth associated with carbon-source switching, measured as normalized *ΔΔAUC*, spanned a narrower range in the KSY1.v3 strains (-127.29 to +194.90 OD₆₀₀ x min; **Fig. 7A**) than the same RBP and lncRNA subset of KSY1.v1 strains (-833.9 to +145.4 OD₆₀₀ x min; **Supplementary Figs. S5D, S6D**). This result further demonstrates that KSY1.v3 mitigates toxic effects. Next, we evaluated galactose-induced growth delay for select combinations of RBP-Sir2 fusions and lncRNA arrays from our previous experiments.

**Fig. 7.**
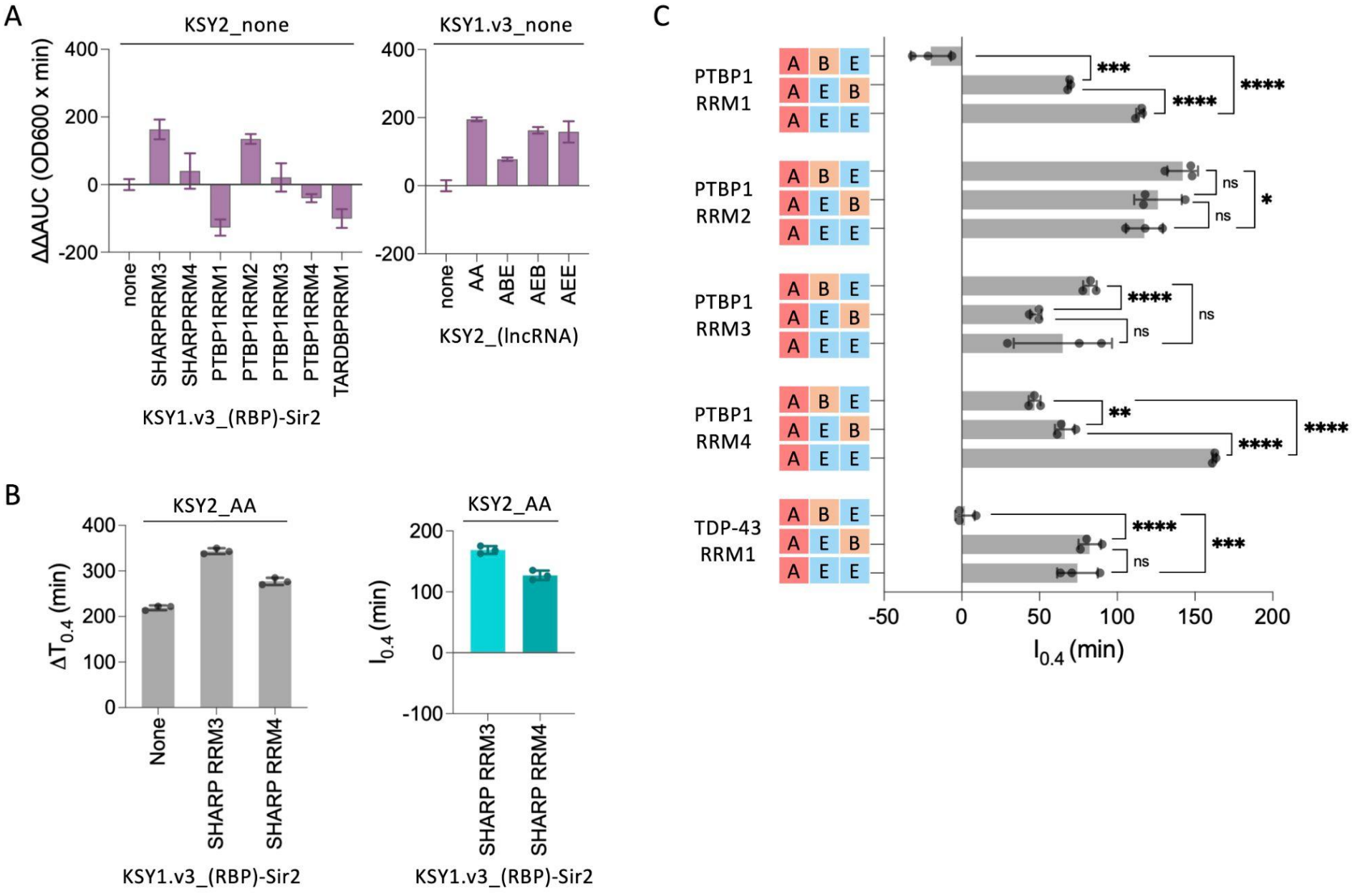
Functional assessment of select lncRNA-RBPs in KSY1.v3. (A) Difference-in-differences of the area under the growth curve (*ΔΔAUC*) for the single-component controls: RBP-Sir2 fusions expressed without a synthetic lncRNA array (KSY2_none) and synthetic lncRNA arrays expressed without an RBP-Sir2 fusion (KSY1.v3_none). (B) The AA array alone and paired with SHARP RRM3-Sir2 or SHARP RRM4-Sir2, shown as growth delay (*ΔT_0.4_*, upper) and as the corresponding interaction contrast (*I_0.4_*). (C) Interaction contrast (*I_0.4_*) for the arrays ABE, AEB and AEE, paired with the indicated RBP-Sir2 fusions. Data are shown as mean ± SD from three technical replicates. Statistical significance was assessed using unpaired, two-tailed t-tests: not significant (ns); *p* ≤ 0.05 (*); *p* ≤ 0.01 (**); *p* ≤ 0.001 (***); *p* ≤ 0.0001 (****).

In our previous A-motif array experiments with KSY1.v1, AA showed the largest interaction contrasts for RBM15 RRM3-Sir2 and RRM123-Sir2. For SHARP RBPs, the response to AA was less clear. RRM4-Sir2 showed a negative interaction contrast, and the culture expressing RRM3-Sir2 with AA did not reach OD_600_ = 0.4 in galactose, precluding calculation of *I_0.4_* (**Fig. 3C, D**). We tested these combinations with KSY1.v3 and observed that cultures crossed OD600 = 0.4 and grew to saturation in both carbon sources. In KSY1.v3, both fusions yielded positive interaction contrasts with the AA array, with *I_0.4_* values of 169 min for RRM3-Sir2 and 126 min for RRM4-Sir2 (**Fig. 7C**). Thus, KSY1.v3 made the AA/ RRM3 contrast quantifiable and revealed a positive contrast for AA/ RRM4.

We next compared three heterotypic arrays, ABE, AEB, and AEE, to re-examine how motif-block order and composition influence the responses of specific RBP domains. ABE preserves the relative order of the three source regions in native XIST. AEB swaps the positions of B and E, and yielded positive interaction contrasts with more fusions than ABE in the KSY1.v1 screen (**Fig. 5A, C**). AEB paired with either PTBP1 RRM2 or RRM3 also ranked among the largest positive contrasts in the screen (**Fig. 5B**). AEE shares the first two blocks with AEB and replaces the terminal B block with E. AEE likewise yielded positive contrasts with E-associated RBPs, PTBP1 RRM2 and RRM3, but lost positive interaction contrasts with A- and B-associated RBPs. The contrasts for AEB/ PTBP1 RRM1 and RRM4, and AEE/ PTBP1 RRM1 were unavailable, limiting comparisons within this subset (**Fig. 5A, B**).

To further investigate the pronounced effects of motif composition on E-associated PTBP1 RBP activity, we tested all four PTBP1 RRMs in KSY1.v3. The KSY1.v3 panel provided 3 of the 12 interaction contrasts that were previously unavailable for the KSY1.v1 screen. For RRM1 and RRM4, *I_0.4_* increased when the E block moved from the third to the second position (ABE to AEB) and increased further when the terminal B block was replaced with a second E block (AEB to AEE) (**Fig. 7D**). RRM2 and RRM3 yielded less significant differences in contrasts, indicating that the response to the same block swap differed among PTBP1 domains. To extend the analysis to another E-associated protein, we tested TDP-43 RRM1, which had been excluded from the KSY1.v1 screen because its expression strongly impaired growth. In KSY1.v3, TDP-43 RRM1 yielded similarly larger contrasts for AEB and AEE compared to ABE. This suggests that repositioning E and substituting B for E enhances E-associated protein behavior in this system.

## DISCUSSION AND CONCLUSIONS

We have established an orthogonal synthetic system that allows us to isolate and observe a critical first step in the process of lncRNA-mediated chromatin organization: the interaction of RBP domains with RNA sequence motifs. In their natural context, the binding of each individual RBP might be sensitive to the sequence-dependent folding dynamics of the lncRNA as it emerges from the transcription complex. This specific step is difficult to study within the context of cells where multiple RBPs are expressed, potentially at varying levels over time and in different conditions. Our system isolates lncRNA-RBP interactions from this context, enabling interpretable comparisons. A positive result is interpreted as a lncRNA motif and RBP domain pair that is sufficient to direct a chromatin-modifying activity to a locus, albeit not exactly what occurs for full length *XIST* in the context of X-inactivation^11,19,22^.

Although biologically simplified, our system generated key insights about the function of repeat motifs from the XIST A region. First, readout (measured as growth delay on medium lacking uracil) did not scale linearly with A-motif copy number. Prior work with an autosomal transgene on a human chromosome showed an approximately linear relationship between A-motif number and GFP reporter gene silencing for constructs with two to six monomers, however copy numbers above the native count were not tested^50^. In our study, the constructs with the strongest silencing, RBM15 RRM123 and RRM3, showed increased silencing from four to eight motifs, but this effect diminished at twelve motifs.(**Fig. 3D**). Our *in vitro* binding data showed that RBP affinity did not increase from eight to twelve A-motifs, suggesting that a lack of enhanced affinity may underlie weaker regulatory activity in the yeast reporter system. Notably, our 8-motif synthetic array mirrors the evolutionarily conserved motif count of 8 or 9 copies, e.g. 8.5 copies in human *XIST* and 8 - 9 copies in 22 of 27 mammals^50^, linking mechanistic data to observations from comparative evolution. *In vitro* binding data reported here (**Fig. 3E**) and by others^15^ also suggest that a solely affinity-driven mechanism should result in strong growth delay for the 4x motif array. However, the 4x array showed little or no silencing in our reporter system, underscoring the value of testing lncRNAs co-transcriptionally.

Second, our analysis of A-motif arrays showed that isolated domains from the same RNA-binding protein can differ in silencing activity and that their relative activities in yeast do not necessarily follow from *in vitro* binding studies. SHARP RRM3 alone showed a stronger effect compared to RRM4, although SPEN binding to *XIST* has been shown to require RRM4 in constructs spanning RRM1-4 and RRM2-4^15^. RBM15 RRM3 performed better than RRM23, while *in vitro* binding data suggest that RRM2 and RRM3 are coaxially stacked and drive RNA binding together^13^. These results identify A-motif copy number and RBP domain composition as determinants of silencer recruitment in our engineered yeast system, and highlight the value of testing these features in cells alongside *in vitro* binding measurements.

Applying our platform to an expanded panel of XIST lncRNA motifs and RBPs revealed that silencing activity depended on motif composition and on the linear order of motif blocks. We attempted to achieve selective interaction with B, or E-repeat associated RBPs by selecting short lncRNA modules based on the presence of recurring motifs and positional overlap with high-probability binding sites for specific RBPs. Our homotypic arrays showed very limited specificity, where an A-motif array acted strongest with a SHARP-derived RBP, while the B-motif array acted strongest with A- and E-associated RBPs, and the E-motif array showed weak activity with all RBPs. It is possible that the computational selection approach was not sufficient, or that the 12x configuration interfered with lncRNA structure and function, as we had observed with the 4x, 8x and 12x A-motif experiments. Therefore, it will be important to systematically screen additional lncRNA motifs with varying numbers of motif copies to achieve a functional correspondence between motifs and RBPs.

Interestingly, heterotypic arrays carrying the same motif blocks in different linear orders showed stronger activity than the homotypic arrays. Region E motifs produced greater than additive repression only when they were present along with A or B motifs. Also, the domains that responded were not the ones expected from the region that supplied the motifs. It has been shown that duplication of the E repeat improves the activity of an inducible human *XIST* transgene^67^, and that the human E repeat is required for the recruitment of CIZ1, H4K20me1 and H3K27me3 in addition to its role in localization^68^. Therefore, a contribution of E motifs in a heterotypic context is consistent with their behaviour in mammalian cells. Although PTBP1 and its partners act on the E repeat after silencing is established in the native context^22^, our reporter shows that E-derived motifs can contribute to the establishment of repression when combined with A or B motifs.

Certain limitations are worth considering. Growth curves were used to provide a time-resolved, yet indirect readout of *URA3* reporter repression. However, it would be time and materials-intensive to measure chromatin compaction, histone acetylation, and synthetic lncRNA abundance at the same temporal resolution and at scale. Therefore, the timing of chromatin changes relative to the onset of growth delay is unresolved. It will be important to measure Sir2 occupancy and local chromatin modifications at selected time points to link the growth phenotype to the events underlying repression. Furthermore, the transgenic cassettes themselves influenced growth under different carbon sources (glucose or galactose) independently of co-expression of lncRNA with RBP-Sir2 fusion proteins. The high-copy, G418-selectable KSY1.v1 was utilized to provide stringent selection and a real-time GFP proxy signal for RBP-Sir2 expression. The lower-copy KSY1.v3, which lacks the GFP module, supported more robust growth and made *URA3* expression-dependent responses easier to resolve. The two versions could therefore serve complementary roles, with KSY1.v1 used to monitor effector expression and KSY1.v3 used to verify differences in growth suppression. For instance, both expression systems detected positive interaction contrasts between PTBP1 domains and selected heterotypic arrays. The lower growth burden of KSY1.v3 also enabled quantification of pairings that were difficult to evaluate with KSY1.v1.

Our results show that lncRNA motif arrangement influences repression *in cis*. This sensitivity to motif position parallels a finding by Lu et al. that relocating the A-repeat in mouse Xist altered the binding patterns of SPEN and LBR along the RNA^69^. Our results support a prediction of the model in **Fig. 1A**: changing the order in which motifs are transcribed can alter the regulatory activity of an RNA produced *in cis*. Because the same rearrangements also change the sequence of the completed RNA, the effect could arise from differences in motif folding and accessibility during transcription, after transcript completion, or both. The yeast reporter provides a way to test these possibilities by linking measurements of RBP occupancy during transcription to a functional outcome. For engineered epigenetic systems that use synthetic lncRNA design, the results argue for evaluating motif order and the cognate RBP domain together, since the same rearrangement can have different effects depending on the domain paired with the array.

## METHODS

### Yeast strains and culture conditions

Strains were derived from *S. cerevisiae* BY4741 (*MATa his3Δ1 leu2Δ0 met15Δ0 ura3Δ0*).^44^ Cells were grown at 30 °C with shaking, either in YPD or in synthetic complete (SC) medium with the relevant dropout. The carbon source was 2% (w/v) glucose for non-inducing conditions and 2% (w/v) galactose for inducing conditions. For growth curves, cultures were pre-grown in 2% raffinose for 24h. Assays that read out *URA3* were done in a medium lacking uracil, SC-URA (United States Biological D9535). SC medium containing uracil and all essential amino acids was used for rescue experiments.

### Construction of KSY1 RBP-Sir2 fusion expression plasmids

Assembly fragments described in **Supplementary Table S1** were amplified from parental plasmids with Q5 High-Fidelity DNA Polymerase (New England Biolabs, Ipswich, MA, USA; M0491); templates and primers are listed in **Supplementary Table S2** and cycling conditions in **Supplementary Table S3**. The KSY1 plasmid series (v1, v2, and v3) were constructed from NEBuilder HiFi DNA Assembly reactions (New England Biolabs, Ipswich, MA, USA; Cat. No. E2621S). Myc-P2A-eGFP was built by overlap-extension PCR and combined with PCR-amplified, linear KSY1.v1 via NEB Builder (New England Biolabs, Ipswich, MA, USA; Cat. No. E5510) in a final volume of 10 μl at 50 °C for 1h.

### Construction of the KSY2 integrating reporter vector

Five fragments were amplified with Q5 High-Fidelity DNA Polymerase from the templates listed in Supplementary Table S1; primers and cycling conditions are given in Supplementary Tables S2 and S3. The *URA3* marker was amplified from pAG416GAL-EGFP (Addgene, Watertown, MA, USA; Plasmid #166140). Parts II and IV were amplified using touchdown cycling as specified in **Supplementary Table S3**. Depending on the purity, amplified fragment bands were either extracted from the gel or column purified.

A PstI site within the *URA3* fragment was removed by site-directed mutagenesis with the Q5 Site-Directed Mutagenesis Kit (New England Biolabs, Ipswich, MA, USA; Cat. No. E0554) on the amplified fragment in a 50 µl reaction, and treated with 1 µl of DpnI (New England Biolabs, Ipswich, MA, USA; Cat. No. FD1703) =at 37 °C for 30 min, followed by column purification. Parts IV, I and V were joined by two sequential overlap-extension PCRs. This product, the mutagenized *URA3* fragment and the gel-purified Part II backbone were assembled using NEB Builder.

### Design and construction of RBP-Sir2 fusions

RNA-binding domains included bacterial MCP and human SHARP/SPEN (RRM3, RRM4, RRM23, RRM34T), RBM15 (RRM3, RRM23, RRM123), hnRNPK (full length, KH1, KH2, RGG), hnRNPU (RGG and EXT), ELAVL1, PTBP1 (RRM1-4) and TDP-43 (RRM1 and RRM2) (**Supplementary Table S4**). Coding sequences were ordered as gBlocks (IDT) and cloned into pCR-Blunt II-TOPO (Zero Blunt TOPO kit, Thermo, Cat No. 450245), then moved into the GGDest1_Amp backbone using a single-pot digestion-ligation reaction.^70^ Each RBP module was subcloned into KSY1 using the EcoRI and SpeI sites in frame with Sir2 (amplified from genomic DNA of *S. cerevisiae* BY4741 strain). MCP-Sir2 was amplified from pAJ591and the 7,541 bp recipient backbone was amplified from KSY1.v1 backbone using primers and conditions listed in **Supplementary Table S2 and S3**. The catalytically dead variant was built the same way (details in **Supplementary Table S1)**.

For all cloning procedures, assembly fragments were gel extracted and column purified (Monarch Gel Extraction Kit, New England Biolabs, Ipswich, MA, USA; Cat. No. T1120S), quantified by spectrophotometry (NanoDrop, Thermo Fisher, Waltham, MA, USA). Two microlitres of each assembly were transformed into 50 μl chemically competent Turbo *E. coli* (New England Biolabs, Ipswich, MA, USA; Cat. No. C2984H) and plated on LB agar containing 100 µg/ml ampicillin (Sigma-Aldrich; Cat. No. A9518). Clones were screened by colony PCR and verified by Sanger sequencing (Genewiz).

### Synthetic lncRNA arrays and transfer into KSY2

*XIST*-derived repeat arrays were built using the iterative Golden Gate strategy of Kim et al.,^57^ in which 4x modules are assembled first and then extended into 8x and 12x arrays. Repeat A arrays of four, eight or twelve copies of the 46-nt RepA consensus were used for the repeat-number experiments. EcoRI/PstI-digested *XIST* array fragments were ligated with linearized KSY2 (EcoRI/PstI) using NEB Quick Ligase (M2200L). The 25x MS2 stem-loop array was inserted by Gibson assembly. Transfers were confirmed by colony PCR and sequencing before yeast transformation.

### Chromosomal integration of KSY2 to produce stable strains

5 µg of KSY2 was linearized with SfiI and HindIII for 60-90 min, verified on a 0.8% agarose gel and column purified using DNA Clean & Concentrator-25 (Zymo Research, Cat No. D4033). One microgram of linearized DNA was used per transformation. Yeast competent cells (*S. cerevisiae* BY4741) were prepared from a YPD culture grown to 1 x 10^7^ cells/ml, pelleted at 3,000 rpm for 3 min, washed once in 1 ml water and once in 1 ml TE/LiOAc, and resuspended at 2 x 10^9^ cells/ml in 300 µl TE/LiOAc (10 mM Tris-HCl pH 7.5, 1 mM EDTA, 100 mM lithium acetate). For each transformation, 50 µl of competent cells were mixed with 1 µg of linearized KSY2 and 5 µl single-stranded carrier DNA (10 mg/ml) denatured at 100 °C for 5 min and incubated on ice, diluted with 300 µl PEG solution (40% w/v PEG in TE/LiOAc), vortexed and incubated at 30 °C with agitation for 30 min. Transformations were supplemented with 35 µl DMSO, heat-shocked at 42 °C for 15 min, pelleted at 13,000 rpm for 1 min, washed in 1 ml H_2_O, resuspended in 100 µl H_2_O and plated on selective medium.

### Confirmation of KSY2 integration by junction PCR

Genomic DNA was extracted from lysates made by resuspending a colony in 30 µl water, heating to 95 °C for 10 min and spinning at top speed for 5 min; 4 µl of the supernatant was used per a 20 µl reaction. PCR was performed in 10 µl reaction using DreamTaq Green PCR Master Mix (2X) (Thermo Scientific, Cat No. K1081) at 60 °C with 40 s extension, distinguished integrants from the parent.

### Transformation of KSY1 plasmids into stable KSY2 strains

Integrants were selected on medium lacking uracil (SC-Ura dropout medium) (United States Biological D9535). Colonies start to appear from 48 h and were grown on to 96h before being patched onto SC-Ura, then restreaked onto fresh uracil-dropout and 5-FOA plates for screening (done only for the KSY2 integrants). KSY2 strains were then transformed with the relevant KSY1 plasmid the same way. KSY1.v1 transformants were selected on YPD with G418 at 200 µg/ml, and KSY1.v2 and KSY1.v3 transformants in medium lacking leucine (Drop-out Mix Synthetic Minus Leucine, Uracil w/o Yeast Nitrogen Base (DO, Dropout, Powder, Cat No. D9539-07)). Single colonies were picked and expanded before the growth assays.

### Liquid growth assays, spotting assays and GFP measurements

Strains were inoculated into 2 ml SC-Ura containing 2% (w/v) raffinose and grown overnight at 30°C, 200 rpm, with 200 μg/mL G418 for strains carrying KSY1.v1. Time course growth assays were performed with cultures diluted to OD600 = 0.1 in SC-Ura 2% galactose for induced “Gal (ON)” samples and SC-Ura 2% glucose for control “Glu (OFF)” samples. For the Galactose pre-induction, strains were grown on 2% (w/v) galactose for 48 h after initial 24h of 2% raffinose. All the growth assays were carried out in 96-well plates (ThermoScientific, Catalog No. 260860) loaded with 150 µl per well, 3 replicate wells per condition, and measured on a BioTek plate reader (Eon Microplate Spectrophotometer) with continuous shaking at 30°C, and paused for one read every 10 min for 36 h. For growth assays of KSY1.v2, strains were grown in SC medium lacking leucine and uracil (United States Biological D9539-07), while the uracil rescue experiments were done on SC medium lacking leucine only (United States Biological D9525).

For the yeast spotting, yeast cultures were brought to the same starting density (OD600 = 1) and diluted tenfold in series from 10^-1^ to 10^-6^. Three microlitres of each dilution were spotted onto SC-Ura agar, with or without G418 as the strain required, or onto plates containing glucose or galactose. Plates were kept at 30 °C and imaged after 2-3 days.

For KSY1 constructs carrying P2A-linked eGFP, fluorescence was read alongside OD600 on a BioTek Synergy H1 Microplate Growth Reader at 15 minute intervals. GFP and OD600 values were background-subtracted by the mean of triplicate readings from media without cells. GFP signal (RFU) was normalized by OD600 (GFP RFU/OD600) to correct for culture density.

### Growth curve quantitative analysis

OD600 measurements were collected at 10 min intervals over 2,170 min. Individual growth curves were analyzed without smoothing or baseline subtraction. OD600 thresholds ranging from 0.2 to 0.8 in increments of 0.1 were evaluated using strains expressing RBP-Sir2 fusions in the absence of synthetic lncRNA arrays (KSY2_none) (**Supplementary Fig. S5**) and strains expressing synthetic lncRNA arrays in the absence of RBP-Sir2 fusions (KSY1_none) (**Supplementary Fig. S6**). Measurement completeness was determined separately for glucose and galactose as the proportion of recorded growth curves reaching each threshold (**Supplementary Figs. S5A, S6A**). The time required to reach a specified OD600 threshold (*θ*) was determined for each replicate by linear interpolation between consecutive measurements spanning the threshold. For the first upward crossing, the crossing time was calculated as:

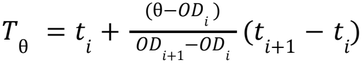

where *OD_i_* and *OD_i+1_* are the optical density measurements immediately preceding and following the threshold crossing, respectively, and *t_i_* and *t_i+1_* are the corresponding measurement times. Crossing times were not extrapolated for curves that did not reach the specified threshold during the observation period.

Growth delay (*ΔT_θ_*) was calculated as the difference between mean threshold-crossing times in each carbon source, galactose (Gal) and glucose (Glu) only when at least two replicate cultures reached the specified *θ* under each carbon source:

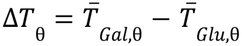

Positive values indicate delayed growth in galactose relative to glucose. Replicate variability was assessed by calculating the standard deviation of *T_θ_* within each strain and carbon-source condition for which at least two crossing times were available (**Supplementary Fig. S3B, S4B**).

Cumulative growth was quantified for each replicate (**Supplementary Figs. S5C**, **S6C**) over the full observation period as OD600 x min by calculating the area under the OD600 growth curve (AUC) using trapezoidal numerical integration:

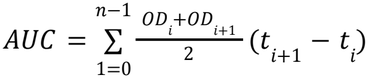

Carbon-source-dependent differences in cumulative growth (*ΔAUC*) were calculated by subtracting the mean glucose AUC from each replicate (*r*) galactose AUC for a given strain (*s*):

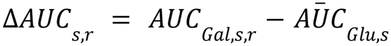

To assess the independent contributions of RBP-Sir2 expression and synthetic lncRNA architecture to carbon-source-dependent growth effects, *ΔAUC* values were calculated for strains expressing either RBP-Sir2 fusions alone (KSY2_none) or synthetic lncRNA arrays alone (KSY1_none). Individual ΔAUC values were normalized to the mean ΔAUC of the strain lacking both components (KSY1_none, KSY2_none) to obtain *ΔΔAUC* values:

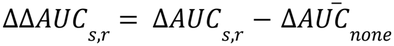

Negative *ΔΔAUC* values indicate a greater reduction in cumulative growth in galactose relative to glucose than observed for the strain lacking both components (**Supplementary Figs. S5D**, **S6D**).

Growth-delay interaction contrast mean (*I_θ_*) or per replicate (*I_θ,r_*) for *θ* = 0.4 was calculated for each lncRNA/RBP-Sir2 combination. The interaction contrast was calculated as the difference between the observed growth delay (*ΔT_l,p_*) and expected growth delay under an additive model based on the corresponding single-component controls and the strain lacking both components:

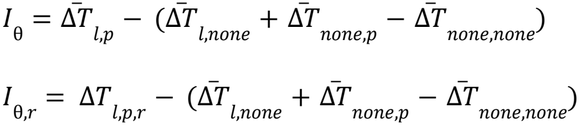

where *l* is the synthetic lncRNA, *p* is the RBP-Sir2 <u>p</u>rotein, and *none* denotes the absence of the corresponding component (KSY1_none or KSY2_none). Positive and negative *I_θ_* indicate growth delays greater and less than the additive expectation, respectively, and were calculated only when numerical *ΔT_θ_* values were available for all four strain combinations.

OD600 time-course data from BioTek Gen5 (v.2.06) were manually organized in Microsoft Excel (v.16.114). Growth curve processing and quantitative analyses were performed using Python scripts generated and executed in ChatGPT (OpenAI). Individual replicate values and summary statistics were exported as spreadsheet files (.xlsx) and used to generate heatmaps, bar charts, line plots, and box plots in GraphPad Prism (v.11.2.0).

### RNA transcription and purification

Forward and reverse primers (Integrated DNA Technologies) were designed to amplify 4xA, 8xA, and 12xA array-encoding DNA: Forward 5’-<u>aagctttaatacgactcactatagg</u>cccgccgccaccatg-3’; Reverse 5’-gcaattaatgtgagttagctcactcattagg-3’. The forward primer included a 5’ extension (underlined) encoding the T7 promoter followed by 5’-GG to facilitate *in vitro* transcription by T7 polymerase. The PCR amplicon was purified using the Monarch^®^ PCR & DNA Cleanup Kit, followed by SpeI-HF^®^ digestion and additional cleanup.

Following reaction optimization of each template with MgCl_2_ titrations, RNAs were *in vitro* transcribed in the following 500 μL reactions: 80ng of DNA template, 50 μl of 20X transcription buffer (100 mM Tris-HCl pH 8, 100 mM spermidine, 200 mM DTT), 100 μl 50% w/v polyethylene glycol (PEG) 8000 (Millipore Sigma, cat No. 81268), 80 μl of 100 mM each rNTP (Jena Bioscience), 40 μl of in-house T7 polymerase (10 mg/ml), and 20 - 40 mM MgCl_2_, incubated at 37°C for up to 1 hour. Products were confirmed on a 1% formaldehyde-agarose gel (Sigma Sldrich, cat No. 252549). Reactions were purified by precipitation with 1:1 7.5 M lithium chloride (LiCl) precipitation at -20°C for 30 mins, and centrifugation at 12,000 xg for 15 mins at 4°C. The pellet was soaked with 2.5 volumes of 70% ethanol for 2 mins, air-dried for 15 mins, and resuspended in water to the desired concentration.

### Protein expression and purification

Sequenced protein construct plasmids were transformed into BL21-DE3 competent cells made in house. Cells were grown in LB Broth (Miller) up to OD_600_ = 0.8 before protein production was induced by addition of IPTG (AmBeed, cat No. A193402) to a final concentration of 1 mM for 1 L LB broth (MP Biomedicals, cat No. 1005361). Cultures were pelleted by centrifugation (8,000 rpm, 30:00 minutes) following overnight induction. Pellets were resuspended in 25 ml resuspension/wash buffer (50 mM Tris-HCl 7.4, 300 mM NaCl, 10 mM imidazole, 5 mM βME) with supplemented DNAse I (4 µg/ml) (Millipore Sigma, cat No. 10104159001), RNAse A (4 µg/ml) (Millipore Sigma, cat No. 10109142001), lysozyme (60 µg/ml) (MP Biomedicals, cat No. 100834), and AEBSF-HCl protease inhibitor (1 mM) (GoldBio, cat no. A-540-2.5) at 4°C for 10 minutes. Cells were lysed by sonication (amplitude 35, 15s on, 20s off, 3:00 duration) on ice.

Cell lysate was then pelleted by centrifugation (20,000 rpm, 60:00 minutes). Flowthrough from cell lysate was passed twice through a Ni-affinity column (NEBExpress Ni Resin S1428S). The column was passed three times with wash buffer followed by two 10 ml passes with elution buffer (50 mM Tris-HCl 7.4, 300 mM NaCl, 250 mM imidazole, 5 mM βME). Protein-containing fractions were then placed in appropriately sized dialysis tubing with Tobacco Etch Virus (TEV) protease in 1 L of wash buffer (no imidazole) overnight at 4°C with mild stirring for TEV cleavage. TEV fractions were then passed twice through a Ni-affinity column, followed by 2 washes and 2 elutions. Protein-containing fractions were concentrated to 5 ml for size exclusion chromatography (SEC) on a Cytiva AKTA pure. SEC was run on a HiLoad 16/60 Superdex 75 prep grade column in the storage buffer (100 mM NaCl, 25 mM Na-P pH 7.5., 5 mM βME). Protein-containing fractions were checked by in-house SDS-PAGE gel, concentrated, aliquoted, flash-frozen, and stored in the -80 °C. Protein concentrations were determined using the Thermo Scientific™ NanoDrop™ by measuring A280.

### Filter dot blot assays (FDB)

Nylon (0.45 µm; Cytiva) and nitrocellulose (0.45 µM; BioRad) membranes were soaked for 30 min in a low-salt FDB buffer solution (25 mM Na-P pH 7.5, 50 mM NaCl, 5 mM βME) to maintain the nylon membrane’s ionic strength. Cy5-labeled RNAs were diluted to 1 nM, mixed with serial diluted concentrations of protein in the same buffer to a final volume of 20 µl, incubated at room temperature for 5 min, and brought up to 80 µl with FDB buffer. The filter dot blot apparatus was assembled per manufacturer instructions (BioRad170-6545). Membranes were washed with 60 µl per well with FDB using a gentle gentle vacuum flow rate, set to air exposure while loading 70 µl of each sample, then set to vacuum exposure. The wells and membranes were washed with 70 µl of buffer with vacuum, then air-dried. The membranes were imaged on a BioRad ChemiDoc Touch Imaging System under u.v. using the Cy5 Fluorophore (emission = 670 nm). Dot intensity from both membranes were quantified using ImageJ, and binding affinities were calculated in Prism using the specific hill graph fit 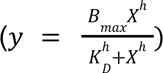.

### Yeast RNA extraction

Total RNA was extracted from yeast strains grown under galactose-induced and non-induced conditions. Yeast strains were grown overnight in SC-URA medium (Yeast Nitrogen Base, Sigma-Aldrich, Cat. No. Y0626; Yeast Synthetic Drop-out Medium Supplements without uracil, Sigma-Aldrich, Cat. No. Y1501) with 2% glucose and 200 μg/mL G418 (Thermo Fisher Scientific, Cat. No. 11811031). Subsequent culture conditions were maintained as described previously (in 2% raffinose). Cultures were finally grown in 2% galactose (induced) or 2% glucose (non-induced) for 4-6 h until they reached an OD600 of 0.4-0.6. For this experiment, all cultures were grown in 1.5 mL tubes. Cells were harvested by centrifugation and either flash-frozen and stored at -80 °C or used immediately for RNA extraction.

Yeast RNA was extracted using the hot-phenol extraction method. In brief, cells were re-suspended in 400 μL TES (10 mM Tris HCl, pH 7.5, 10 mM EDTA, 0.5% SDS) 400 μL of acid phenol pH 6.7 was added, and the mixture was incubated at 65°C for 60 min. The aqueous phase was transferred to a new tube and mixed with 400 μL of acid phenol (pH 6.7) then with 400 μL of chloroform then vortexed, and centrifuged at 14,000 xg for 5 min at 4°C. The aqueous phase was precipitated with 100% EtOH. The RNA pellet was resuspended with 20 - 50 μL RNAse free MilliQ water to a concentration of 24 - 3000 ng/μl and stored at -20 °C.

### cDNA synthesis and RTqPCR for uracil expression analysis

cDNA was synthesized from 600 ng total RNA using SuperScript IV reverse transcriptase (Invitrogen, Cat No. 18090050), with random hexamers in a 20 µL reaction according to the manufacturer’s instructions. Quantitative PCR was performed on a Bio-Rad CFX96 Real-Time PCR Detection System using TaqMan Master Mix (Thermo Fisher Scientific, Cat No. 4304437) in a 20 µL reaction as follows: 75 ng total cDNA, FAM-labeled 1X TaqMan Gene Expression Assay (Thermo Fisher Scientific) specific to *URA3* (Sc04116610_s1) or the reference gene *ACT1* (Sc04120488_s1). Each reaction was run in duplicate and fluorescence reads were obtained for 40 cycles. Cq values were determined with CFX Maestro software (v 5.3) using single threshold Cq determination. Relative expression was calculated by the ΔΔCq method, with *URA3* normalized to *ACT1* and expressed as fold change (2^−ΔΔCq^) in induced relative to non-induced cells. Data was plotted using Graph Pad Prism v11.

### RBP-RNA binding predictions

BERT-RBP models were trained and RBP-RNA binding prediction profiles were generated as previously described (Kratz & Smith 2024)^55^. Briefly, BERT-RBP classification models^56^ using 3mer tokenization were trained to predict RBP binding to an RNA sequence using training data from RBPSuite^71^. Training data consisted of 101nt sequences centered on eCLIP-seq peaks as positive training data and sequences with no eCLIP peaks from the same gene as negative training data. To facilitate comparison across BERT-RBP models, model outputs were Min-Max normalized using the minimum and maximum output values for the final testing subset of the training data.

RBP binding predictions were generated across the mature *XIST* sequence by subsetting the sequence into overlapping 101nt segments, centered 10nt apart, along the length of the sequence, and passing each segment through the BERT-RBP models. *XIST* sequence for ENST00000429829.6 from Gencode V44 was downloaded using UCSC’s Table Browser. Predictions were only run on exonic regions of the transcript. Heatmaps were created using the Seaborn (v0.12.2) clustermap function with parameters vmin=0, vmax=1, col_cluster=False, all other parameters used default values.

### MEME suite analysis

To identify conserved lncRNA repeat motifs within *XIST* repeat regions for subsequent motif design, motif elicitation was performed using MEME Suite (version 5.5.7)^54^. The algorithm was executed in Classic discovery mode against the standard RNA sequence alphabet, employing a 0-order background sequence model. To account for variable occurrence frequency across the transcript, a site distribution allowing any number of repetitions (anr) was specified. The search parameters were explicitly constrained to output a single motif, with the sequence width restricted to between 6 and 20 nucleotides and total sites capped between 2 and 600.

## DATA AND CODE AVAILABILITY

Full length annotated sequences of the plasmid vectors used in this study, KSY1.v1 (KSY1), KSY1.v2, KSY1.v3, and KSY2 are provided in a Haynes lab public collection at Benchling: https://benchling.com/s/seq-XkMsTUxFxwmoJcny22yW?item_id=seq_rrKPznHbmq&m=slm-OBCqP4HzTQfgutQaVB85. Python scripts for calculating OD₆₀₀ threshold-crossing times, growth delays, interaction contrasts, and areas under growth curves are available at https://github.com/drkahaynes/synthetic-lncRNA-yeast-analysis.

## ACKNOWLEDGEMENTS

The authors thank Dr. Anita Corbett, Dr. Milo Fasken and Dr. Sara Leung (Emory University) for laboratory space and resources for conducting yeast experiments and for the pAC plasmids used in the construction of KSY1.v1. We also thank Dr. Sarah Satola (Emory University) for access to their microplate reader.

## AUTHOR CONTRIBUTIONS

**Shalley Sharma**: Methodology (yeast transgene cassettes, fusion constructs, and strain development), Investigation (yeast growth assays), Validation (DNA sequences and yeast genotype), Formal analysis (preliminary growth-curve analysis), Visualization (draft figures), Writing - original draft. **Seong Hu Kim**: Investigation (assembly of the XIST lncRNA arrays), Formal analysis (MEME motif discovery and prioritization of candidate B- and E-region motifs). **Bryan Eusse**: Investigation (preparation of RNA and protein and execution of *in vitro* binding assays), Formal analysis and Visualization (binding data). **Megan Kratz**: Formal analysis (generation of transcript-wide RBP-binding predictions), Visualization (RBP-binding heatmap). **Sierra M. Simmerman**: Investigation (yeast growth and GFP time courses). **Alfredo Vidal Ceballos**: Investigation (URA3 RT-qPCR), Formal analysis and Visualization. **Keriayn N. Smith**: Formal analysis and Supervision (RBP-binding predictions), Funding acquisition, Writing - review & editing. **Aaron M. Johnson**: Supervision (yeast growth and GFP time courses), Funding acquisition, Writing – review & editing. **Alisha N. Jones**: Supervision (*in vitro* binding and RT-qPCR studies), Funding acquisition, Writing - original draft, Writing - review & editing. **Karmella A. Haynes**: Conceptualization, Formal analysis, Visualization, Supervision, Funding acquisition, Writing - original draft, Writing - review & editing.

