## Supplementary Information for "Engineering Human XIST-Derived RNA-RBP Architectures in Yeast Reveals Combinatorial Design Rules for RNA-Guided Repression"

*Corresponding authors: Karmella A. Haynes, kahayne@emory.edu; Alisha N. Jones, aj3863@nyu.edu



- Supplementary Figure S1. Removal of the PstI site from the URA3 promoter in KSY2.
- Supplementary Figure S2. Data from additional clones carrying the KSY2 lncRNA expression and URA3 reporter cassette.
- Supplementary Figure S3. Measurement of URA3 transcription changes in KSY2_AA yeasts strains expressing Sir2 fusions with A-associated RNA binding proteins.
- Supplementary Figure S4. Quantification of binding affinity between lncRNAs and truncated protein constructs.
- Supplementary Figure S5. Characterization of RBP-Sir2 fusion-dependent growth effects and threshold-crossing measurements.
- Supplementary Figure S6. Characterization of synthetic lncRNA architecture-dependent growth effects in the absence of RBP-Sir2 fusions.
- Supplementary Figure S7. Quantitative heatmap of growth-delay interaction contrasts for synthetic lncRNA arrays and RBP-Sir2 fusions.

- Supplementary Table S1. DNA fragments used for the assembly of KSY1 series plasmids and the KSY2 cassette.
- Supplementary Table S2. Oligonucleotides for PCR amplification of DNA assembly fragments.
- Supplementary Table S3: PCR cycling conditions.
- Supplementary Table S4. RNA binding protein domains and their respective amino acid sequences.

- Appendix 1. Sequences of effector proteins Sir2 and dSir2.
- Appendix 2. Sequences of 25x MS2 and XIST-derived RNA used for array assembly.

A

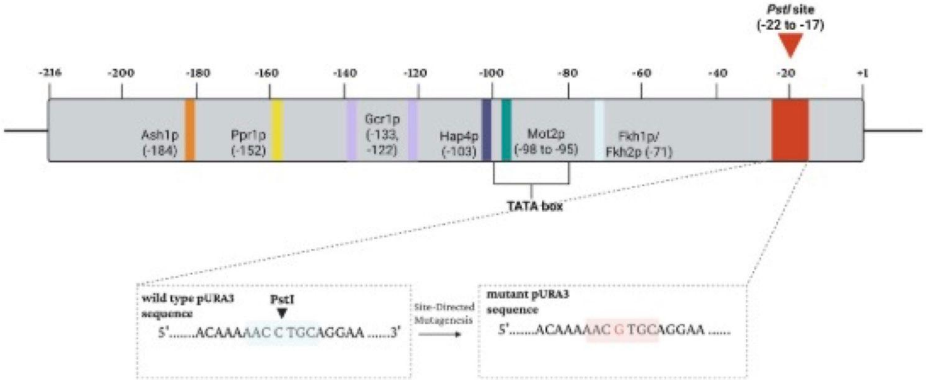



B

| Promoter Binding Site Matches | | | | |
|---|---|---|---|---|
| **Transcription factor** | **Consensus** | **Position** | **Strand** | **Site sequence** |
| Sip4p | TGAATNNAA | −216 to −208 | R | TTCAATTCA |
| Gcr2p | AAAAAATG | −206 to −199 | R | CATTTTTT |
| Gcr1p | TTCNTNTTT | −193 to −185 | F | TTCTTTTTT |
| Rtg3p | TCTTTT | −192 to −187 | F | TCTTTT |
| Ash1p | YTGAT | −184 to −180 | F | TTGAT |
| Hap1p | CCGAAAT / CNGAAAT | −181 to −175 | R | ATTTCGG |
| Hap1p | ACCGANA | −180 to −174 | R | TTTCGGT |
| Gcr1p | TTTCCTT | −174 to −168 | F | TTTCCTT |
| Ash1p | YTGAT | −158 to −154 | F | TTGAT |
| Hap4p | ATTCGG | −155 to −150 | F | ATTCGG |
| Ppr1p | CGGN(6)CCG | −152 to −141 | F/R | CGGTAATCTCCG |
| Hap1p | ATNTCCG | −147 to −141 | F | ATCTCCG |
| Stb5p | ATCTCCG | −147 to −141 | F | ATCTCCG |
| Stb5p | CGGNS | −145 to −141 | R | CTCCG |
| Gcr1p | CTTCC / CWTCC / TTCTTCC | −133 to −129 | R | GGAAG |
| Gcr1p | CTTCC / CWTCC | −122 to −118 | R | GGAAG |
| Hap4p | ATTGGT | −103 to −98 | F | ATTGGT |
| Mot2p | ATATA | −98 to −94 | R | TATAT |
| Mot2p | ATATA | −97 to −93 | F | ATATA |
| Mot2p | ATATA | −96 to −92 | R | TATAT |
| Mot2p | ATATA | −95 to −91 | F | ATATA |
| Fkh1p/Fkh2p | AAACA | −71 to −67 | F | AAACA |
| Gcr1p | TTCNTNTTT | −71 to −63 | R | AAACATGAA |

R-strand sites are shown as forward-strand bases (reverse complement of the consensus)

**Figure S1. Removal of the PstI site from the *URA3* promoter in KSY2.** (A) Map of the 216-bp *URA3* promoter (p*URA3*) with the elements described by Roy et al. (1990): the poly(dA:dT)-rich region (-205 to -157, approximate), the Ppr1p UAS (-152 to -141) and the TATA-related element (-98 to -91). Predicted binding sites for Ash1p, Ppr1p, Gcr1p, Hap4p, Mot2p and Fkh1p/Fkh2p are shown. The four Mot2p hits (-98 to -95) overlap the TATA box and are drawn as one marker. The *PstI* site (CTGCAG, −22 to −17, red) is not overlapped by any mapped site. Positions are numbered from the first base of the ATG (+1). The sequence below shows removal of the site by site-directed mutagenesis, changing C to G at −22, with wild-type on the left, mutant on the right, and the changed base in red. (B) The 23 sites predicted by searching p*URA3* against yeast transcription factor consensus sequences in YEASTRACT, with consensus, position, strand and matching bases. Reverse-strand (R) sites are shown as forward-strand bases. Colored squares match the factors in (A).

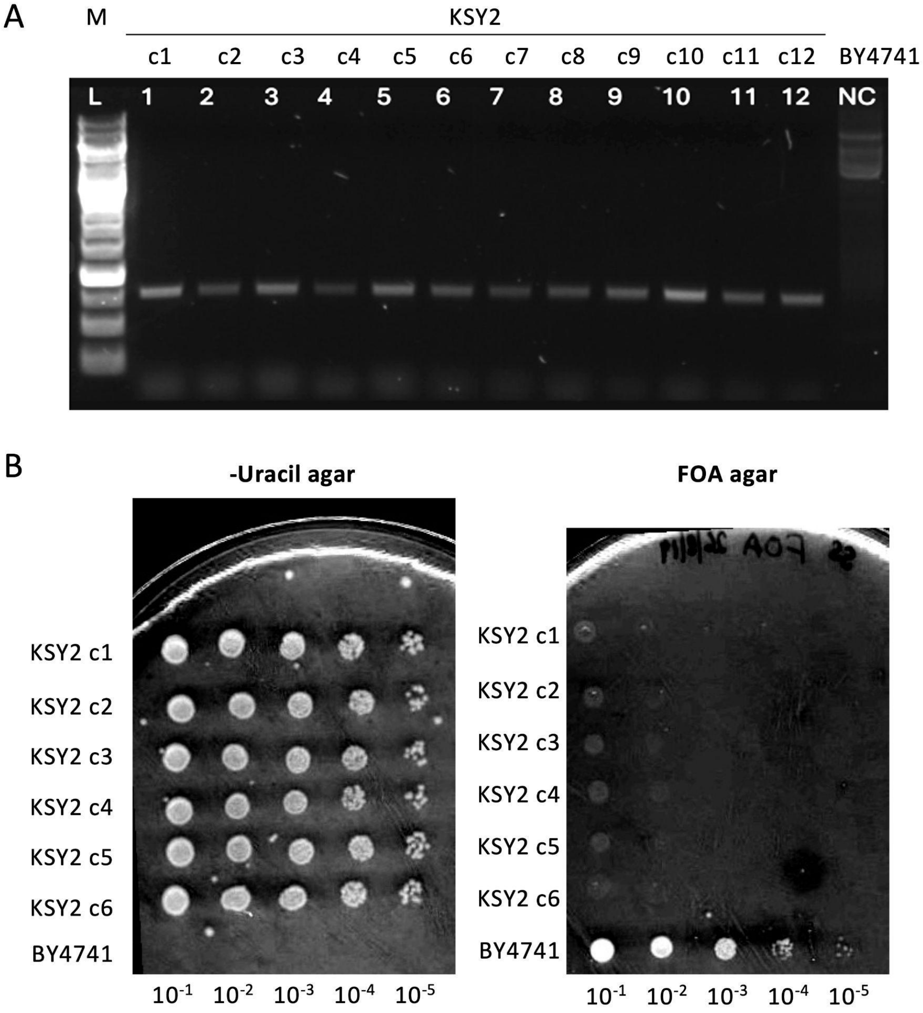


**Figure S2. Data from additional clones carrying the KSY2 lncRNA expression and URA3 reporter cassette.** (A) Agarose gel electrophoresis of PCR products from 12 independent KSY2 colonies (c1-c12) to confirm cassette integration at the *HO* locus. The parental strain BY4741 was used as a negative control (NC). M, GeneRuler 1 kb DNA Ladder, Ready-to-Use (Thermo Scientific, Cat. No. SM0314).(B) Serial dilution spotting assay of six KSY2 colonies (c1-c6) and the parental strain BY4741 on medium lacking uracil (−URA) and medium containing 5-fluoroorotic acid (5-FOA). Growth on −URA medium and sensitivity to 5-FOA in KSY2 colonies indicate a functional *URA3* reporter. BY4741 was included as the *ura3Δ* control. Cells were spotted at tenfold serial dilutions ($10^{-1}$-$10^{-5}$).

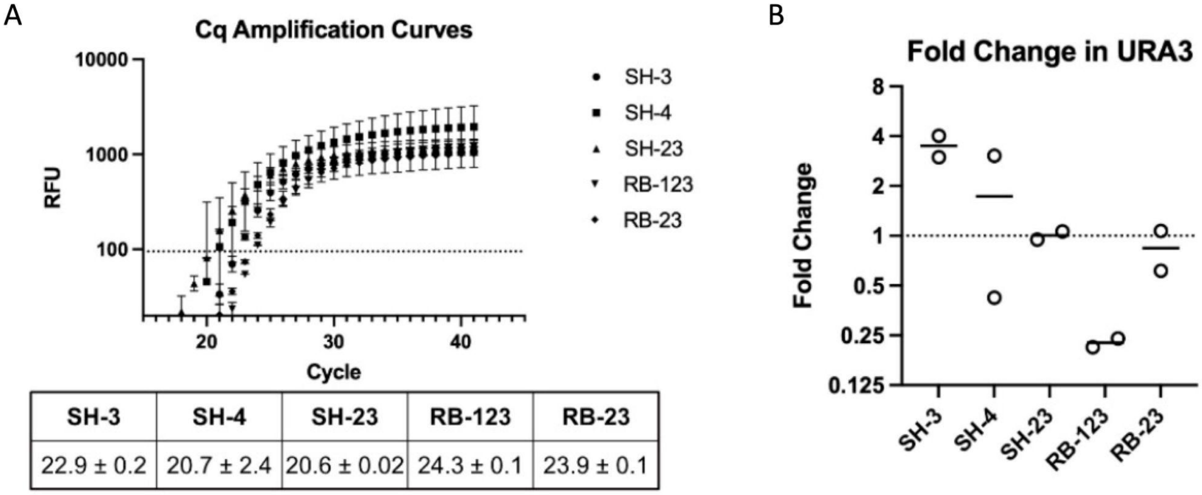


| SH-3 | SH-4 | SH-23 | RB-123 | RB-23 |
| --- | --- | --- | --- | --- |
| 22.9 ± 0.2 | 20.7 ± 2.4 | 20.6 ± 0.02 | 24.3 ± 0.1 | 23.9 ± 0.1 |

**Figure S3. Measurement of URA3 transcription changes in KSY2_AA yeast strains expressing Sir2 fusions with A-associated RNA binding proteins.** (A) Amplification curves showing the quantification cycles (Cq) of DNA of galactose induced yeast strains with a baseline of 95 relative fluorescence units (RFU). SHARP RRM3 (SH-3), SHARP RRM 4 (SH-4), SHARP RRM23 (SH-23), RBM15 RRM123 (RB 123), RBM15 RRM23 (RB 23). Cq values with standard deviation are shown in the lower table. (B) RT-qPCR of URA3 normalized to ACT1 (ΔΔCq), for galactose-induced relative to non induced cells (grown with glucose only). Open circles indicate independent replicates and the bar represents the mean between two replicates. The dashed line at 1 represents no change in URA3 expression in galactose-induced cells relative to glucose cultures.

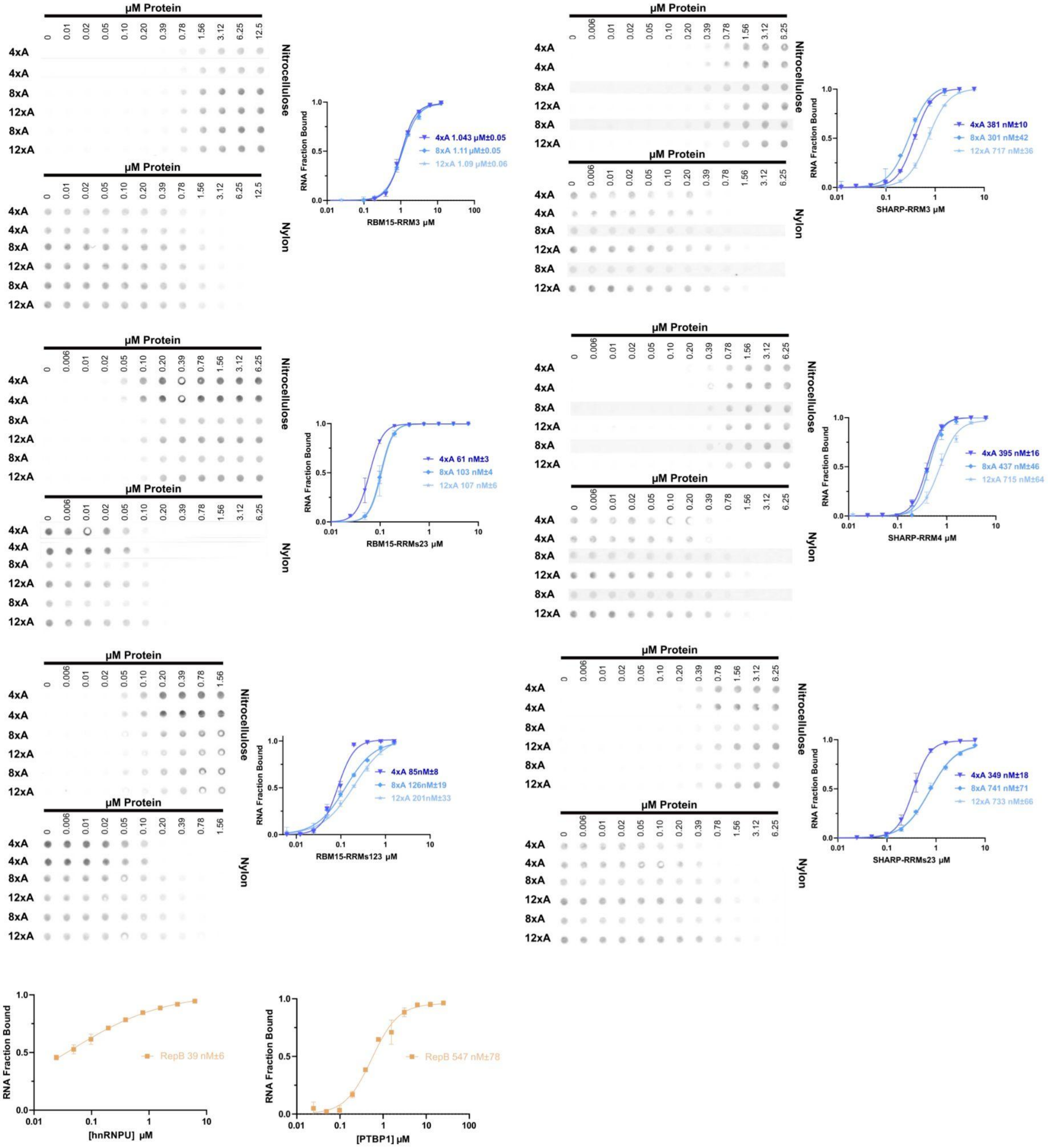



**Figure S4. Quantification of binding affinity between lncRNAs and truncated protein constructs.** The interaction strength between the Cy5-labeled A-motif array (top, blue and purple traces) or B-motif array (bottom, orange traces) and selected protein subconstructs was measured using filter dot blot assays. The absorbance intensity for both nylon and nitrocellulose was detected at 670 nM. The normalized values were fit into the Hill equation to generate binding curves and corresponding $K_D$ values.

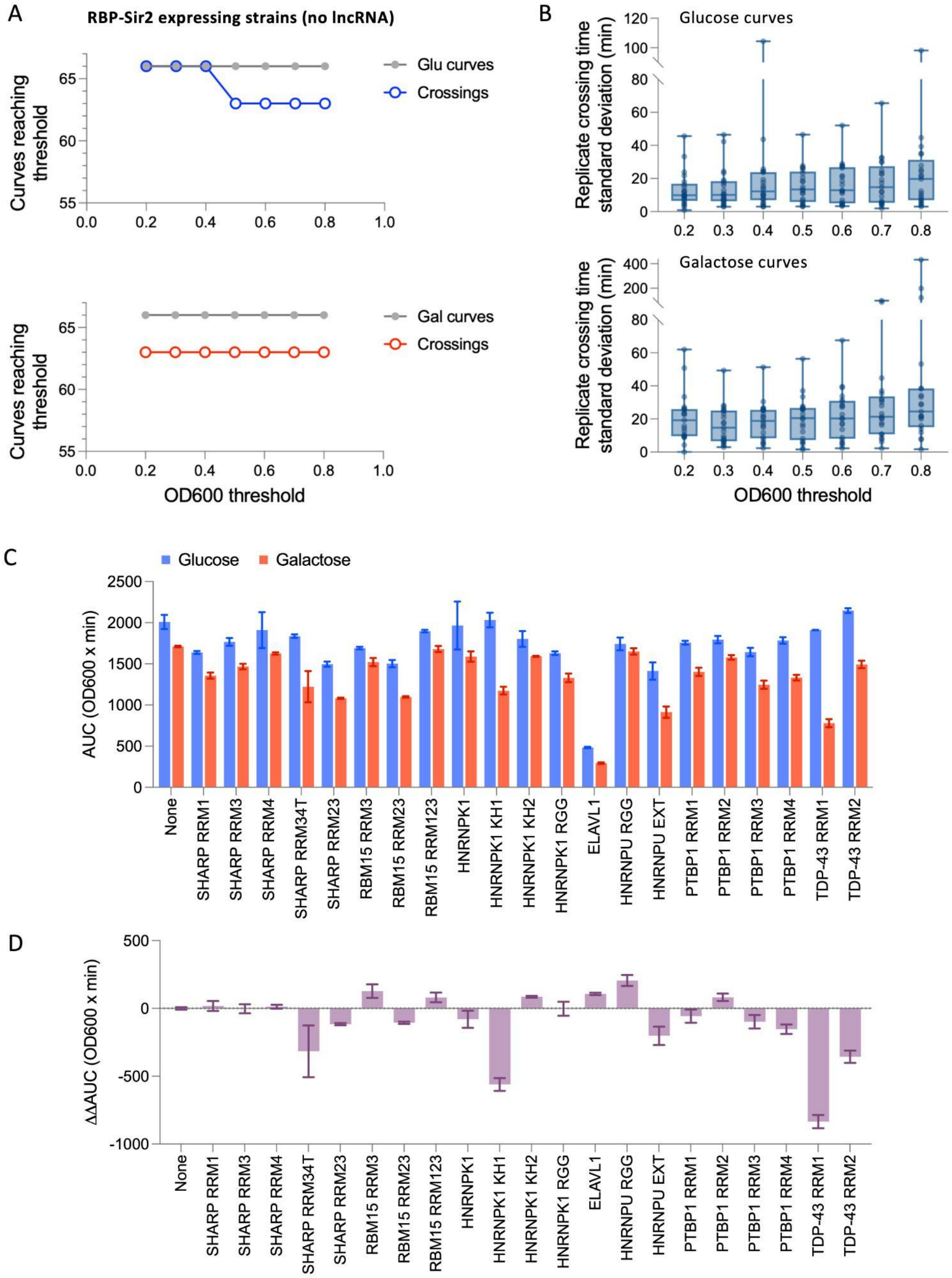



**Figure S5. Characterization of RBP-Sir2 fusion-dependent growth effects and threshold-crossing measurements.** Yeast strains expressing the indicated RBP-Sir2 fusions were cultured in glucose or galactose in the absence of engineered lncRNA motif arrays (KSY2_none). (A) Number of individual growth curves reaching OD600 thresholds from 0.2 to 0.8. (B) Distributions of within-strain replicate standard deviations of threshold-crossing times at each OD600 threshold, shown separately for glucose and galactose. Boxes indicate the interquartile range with the median, and individual points represent RBP-Sir2 conditions. (C) Area under the OD600 growth curve (AUC) for each RBP-Sir2 fusion in glucose and galactose. (D) Difference-in-differences of AUC (ΔΔAUC), calculated as the glucose-to-galactose AUC difference for each RBP-Sir2 fusion minus the corresponding difference for the no-fusion control. Data in C and D are presented as mean ± SD.

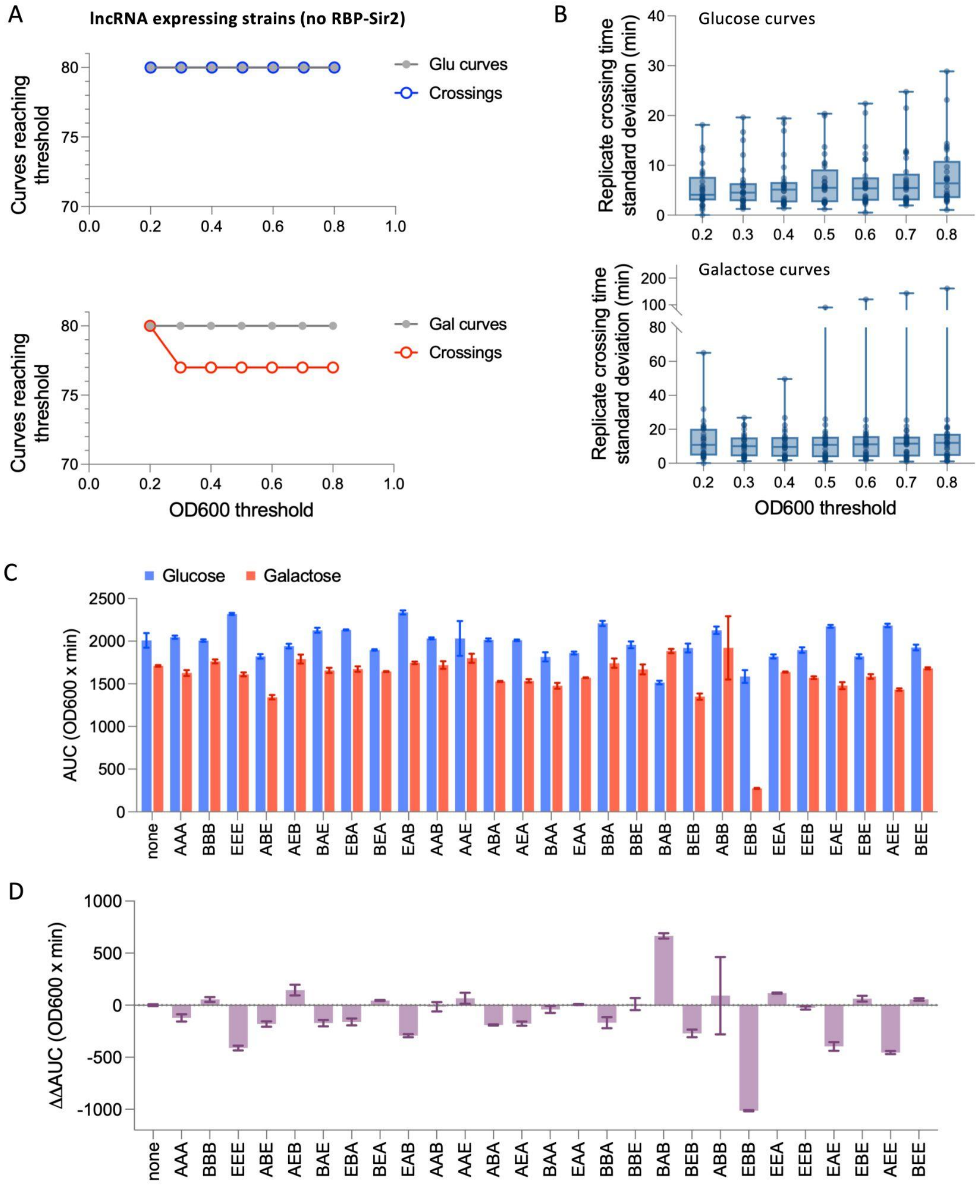


**Figure S6. Characterization of synthetic lncRNA architecture-dependent growth effects in the absence of RBP-Sir2 fusions.** Yeast strains harboring the indicated synthetic lncRNA arrays or the no-array control (KSY2_none) were cultured in glucose or galactose in the absence of RBP-Sir2 fusions (KSY1_none). (A) Number of recorded growth curves and curves reaching each OD600 threshold. (B) Distributions of within-strain replicate standard deviations of threshold-crossing times at each OD600 threshold, shown separately for glucose and galactose. (C) Area under the OD600 growth curve (AUC) for each synthetic lncRNA architecture in glucose and galactose. (D) Carbon-source-dependent differences in AUC normalized to the no-array control (ΔΔAUC), calculated as described in Methods. Data in C and D are presented as mean ± SD (n = 2 - 3).

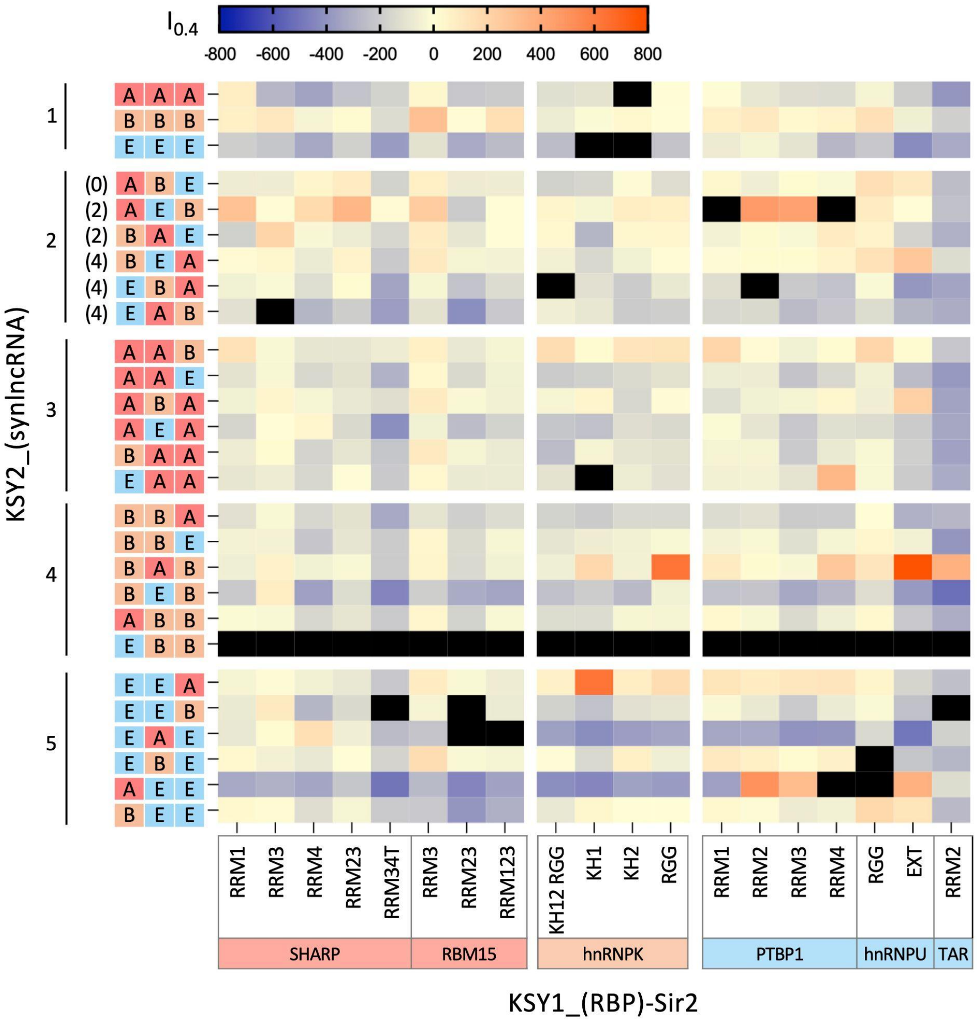


**Figure S7. Quantitative heatmap of growth-delay interaction contrasts for synthetic lncRNA arrays and RBP-Sir2 fusions.** Interaction contrasts ($I_{0.4}$, min) for 27 synthetic lncRNA architectures (KSY2, rows) and 19 RBP-Sir2 fusions (KSY1, columns) are displayed on a continuous color scale. The data correspond to the categorical chart in **Fig. 5A**. Synthetic lncRNA architectures are organized into five groups: homotypic (1), balanced heterotypic (2), A-dominant (3), B-dominant (4), and E-dominant (5) arrays. Motif blocks and RBP families are color-coded according to motif origin and the regional *XIST* binding preferences of the parental RBPs, respectively: A (red), B (orange), and E (blue) repeat regions. Numbers in parentheses indicate the total positional displacement (Spearman’s footrule distance) of motif blocks relative to the reference architecture ABE. Interaction contrasts were calculated as described in Methods. Black cells indicate combinations for which interaction contrasts could not be calculated.

**Supplementary Table S1. DNA fragments used for the assembly of KSY1 series plasmids and the KSY2 cassette.** Lengths are the amplicon sizes with their respective overhangs for the NEB Builder based cloning, wherever applicable.

| Assembly fragment | Length (bp) | Elements | Parental PCR template |
| --- | --- | --- | --- |
| *KSY1.v1: three-fragment NEBuilder HiFi assembly* | | | |
| KSY1.v1 Part I | 4,380 | Part1 of the backbone: Amp marker, 2µ-Ori and pTEF1 | pAC4423 (pAC5-TEF1p-Kozak-SpeI-SphI-Myc-TAA-CYC1t; HIS3, 2µ, ampR) |
| KSY1.v1 Part II | 1,090 | Part2: Cyc1t, backbone sequences | pAC4423 (pAC5-TEF1p-Kozak-SpeI-SphI-Myc-TAA-CYC1t; HIS3, 2µ, ampR) |
| KSY1.v1 Part III | 1,365 | Part3: kanMX cassette | pAC3830 (p427-TEF, TEF1p-CYC1t; kanMX, 2µ, ampR) |
| *KSY1.v1 Myc-P2A-eGFP module: two-fragment Gibson assembly into KSY1.v1* | | | |
| Myc-P2A-eGFP fusion | 817 | Myc tag, P2A, eGFP | Separate P2A and eGFP products, joined by overlap-extension PCR |
| KSY1.v1 backbone | 6,730 | Recipient backbone lacking Myc-P2A-eGFP | KSY1.v1-myc |
| *KSY2: five-fragment assembly* | | | |
| KSY2 Part I | 304 | CYC1 terminator | HO vector |
| KSY2 Part II | 4,627 | HO homology arms, ampR cassette, ColE1 origin | HO vector |
| KSY2 Part III | 1,195 | URA3 marker | pAG416GAL1-eGFP (Addgene #166140) |
| KSY2 Part IV | 94 | Multiple cloning site, no Kozak sequence | Duplexed oligonucleotides |
| KSY2 Part V | 528 | GAL1 promoter | HO vector |
| Mutated pURA3 fragment | 1,159 | pURA3 with internal PstI site removed | Site-directed mutagenesis product of KSY2 Part III |
| Stitched Parts IV + I | 371 | Multiple cloning site, CYC1 terminator | KSY2 Part IV and Part I products |
| Stitched (IV+I) + Part V | 866 | Multiple cloning site, CYC1 terminator, GAL1 promoter | Stitched (IV+I) product and KSY2 Part V |
| *KSY1.v2 and KSY1.v3 only: four-fragment Gibson assembly, replacing the 2µ origin and kanMX marker of KSY1.v1 with CEN/ARS and LEU2* | | | |
| CEN/ARS (v2, v3) | 535 | CEN/ARS origin | pAG416GAL-EGFP |
| Flank 1 (v2, v3) | 420 | Flanking homology region | KSY1-2µ |
| LEU2 marker (v2, v3) | 2,237 | LEU2 marker | pAJ577 |

| | | | |
|---|---|---|---|
| KSY1.v2/v3 backbone, single amplicon | 5,773 | Recipient backbone | KSY1-myc-mcp(no P2A-EGFP) |
| KSY1.v2/v3 backbone, segment 1 | 3,530 | Recipient backbone, part 1 of 2 | Corresponding 2µ construct |
| KSY1.v2/v3 backbone, segment 2 | 1,111 | Recipient backbone, part 2 of 2 | Corresponding 2µ construct |
| *MCP-Sir2 and MCP-dSir2 effector derivatives of KSY1* | | | |
| MCP-Sir2 | 2,073 | MS2 coat protein, S. cerevisiae Sir2 | pAJ591 |
| MCP-dSir2 | 2,073 | MS2 coat protein, catalytically dead Sir2 | pAJ109 |
| MCP backbone | 7,541 | Recipient KSY1 backbone | KSY1-eGFP for the eGFP version; KSY1-myc for the Myc-only version |
| *MS2 reporter derivative of KSY2* | | | |
| 25x MS2 array | 896 | 25 tandem MS2 stem-loops | pAJ202 |
| KSY2 backbone for MS2 insertion | 6,549 | Recipient KSY2 backbone | KSY2 |

**Supplementary Table S2. Oligonucleotides for PCR amplification of DNA assembly fragments.** Lower case marks annealing sequence, upper case marks added overhangs and restriction sites.

| Fragment or reaction | Primer name | Sequence (5′→3′) |
|---|---|---|
| KSY1.v1 Part I | Fwd_PartI_KSY1 | 5’-gggtattctgggcctaggaggccaagagtaat |
| | Rev_PartI_KSY1 | 5’-gagatcaacttttgttcACTAGTTTTGAATTCcttagattagattgctatgc |
| KSY1.v1 Part II | Fwd_PartII_KSY1 | 5’-gcatagcaatctaatctaagGAATTCAAAACTAGTgaacaaaagttgatctctg |
| | Rev_PartII_KSY1 | 5’-gtgaatgctggtcgctatactgacggatctatgcggtg |
| KSY1.v1 Part III | Fwd_PartIII_KSY1 | ccgcatagatccgtcagtatagcgaccagcattcac |
| | Rev_PartIII_KSY1 | tactcttggcctcctaggcccagaataccctcctt |
| Myc-P2A-eGFP fusion and screening | Fwd_myc_P2A | tctgaagaagacttgggttcaggagcaacaaa |
| | Rev_eGFP | aggaaaaggggcctgtttacttgtacagctcgtcc |
| KSY1.v1 backbone | Fwd_backbone KSY1-2u-myc-p2a-egfp | ggacgagctgtacaagtaaacaggccccttttcctttg |

| | | |
| --- | --- | --- |
| | Rev_backbone KSY1-2u-myc-p2a-egfp | tttgttgctcctgaacccaagtcttcttcagagatcaac |
| KSY2 Part I, CYC1 terminator | F_PartI_Hovector_KSY2 | gaattgaaaaggtggtacgagcgtcccaaaaccttc |
| | R_PartI_Hovector_CYC1_MCS-OH | GCGGCCGCTGCAGcgataccgtcgacc |
| KSY2 Part II, HO arms and backbone | F_Part2_HO vector_KSY2 | cgccagatctgtttaaacgagctcgaattaattc |
| | R_Part2_Hovector_KSY2 | ggagaaaataccgcatcaggggtacgacgccattttaag |
| KSY2 Part III, URA3 | F_Part3_Hovector_URA_KSY2 | acttaaaatggcgtcgtacccctgatgcggtattttctc |
| | R_Part3_Hovector_URA_KSY2 | ggttttgggacgctcgtaccaccttttcaattcatc |
| KSY2 Part IV, MCS | F_PartIV_Hovector_MCS | ggtcgacggtatcgCTGCAGCGGCCGC |
| | R-PartIV_Hovector_MCS | caaggagaaaaaaccgcGAATTCGCGGCCGCATC |
| KSY2 Part V, GAL1 promoter | F_PartV_Hovector_Gal1 | ATGCGGCCGCGAATTCgcggttttttctccttgacg |
| | R_PartV_Hovector_Gal1 | caggaattaattcgagctcgtttaaacagatctggcgcgcct |
| URA3 promoter site-directed mutagenesis | F_URA3Pro_SDM | TCGTTTCCTGacaGTTTTTGTTCTGTGC |
| | R_URA3Pro_SDM | AGATAAATCATGTCGAAAGC |
| Amplification of the mutated pURA3 fragment for the KSY2 five-part assembly | URA_pro_PstI:1_FWD | GTTTCCTGCAcGTTTTTGTTCTG |
| | URA_pro_PstI:1_REV | GAAGATAAATCATGTCGAAAG |
| CEN/ARS for KSY1.v2 and v3 | CEN_Fwd | taatggtttcttagtaatcacgtgctataaaaataa |
| | CEN_Rev | aagtgccacctgaacgatcgcttgcctgta |
| LEU2, (from pAJ577) | Leu_fwd_new | accgcatagatccgttcgactacgtcgtaa |
| | Leu_Rev_New | attactcttggcctcctacatacctaatattattgccttatt |
| Flank 1 | Flank_Fwd | caataatattaggtatgtaggaggccaagagtaatagaaaaa |
| | Flank_Rev | tatttttatagcacgtgattactaagaaaccattattatcatga |
| KSY1.v2/v3 backbone | Leu_BB_Fwd | tacaggcaagcgatcgttcaggtggcactt |
| | Leu_BB_Rev | tacgacgtagtcgaacggatctatgcggtgtgaa |
| MCP-Sir2 | MCP-Fwd | GGCCGCATCTAGAatggcttctaacttta |
| | Sir2-Rev (MCP) | acttttgttcACTAGTGAGGGTTTTGGGATGT |
| MCP backbone; four-part assembly | MCP-BB-Rev | GCGGCCGCGAATTCcttagattagattg |

| | | |
|---|---|---|
| | KSY1-SPEN/RBM_BACKBONE_Rev | ATGAACATCCCAAAACCCTCACTAGTgaacaaaagttg |
| MCP-dSir2 | DeadSir2Fwd | GGACTGCAgGAATTCACCATCCCACATATG |
| | MCP-Rev | CATATGTGGGATGGTGAATTCcTGCAGTCC |
| 25x MS2 array | MS2-Fwd-pAJ202 | GGCCGCATCTAGAggagatgcatctagatatc |
| | MS2-Rev-pAJ202 | GGTCGACGGTATCGCcagtcgacgggcccggga |
| KSY2 backbone for MS2 insertion | MS2-KSY2_Fwd (BB) | TACCGTCGACCTCGAGTCATGTAATTAGTTATGTCA |
| | MS2-KSY2_Rev (BB) | ccTCTAGATGCGGCCGCGAATTCGCGGTTT |
| KSY1 colony screening and sequencing | Fwd_Cassette_seq_KSY1 | ttgctcattagaaagaaagc |
| KSY1 cassette sequencing | Rev_Cassette_seq_KSY1 | caagtcttcttcagagatcaac |
| KSY1 colony screening | Sir2_RT_Rev | GGGTTGTTTTCTGATCGCGT |
| KSY2 insert screening | KSY2_Fwd_RepA_Amp | TCTATACTTTAACGTCAAGGAGAAAAAACCGC |
| | KSY2_Rev_RepA_Amp | CGTGACATAACTAATTACATGACTCGAGG |
| Integration junction PCR | KSY2_Int_Fwd_PGal1 | ctttattgttcggagcagtgcgg |
| | KSY2_Int_Rev_HO-R_Genome | CTTGAGATGGCGTATTTCTACTCC |
| Integration confirmation | Fwd_Int-KSY2_HO_R | GGCGTATTTCTACTCCAGCATTCTAG |
| | Rev_Intr-KSY2_HO_L | CCTTTCCCATCGGCGTTGTTG |

**Supplementary Table S3: PCR cycling conditions.** All reactions used Q5 High-Fidelity DNA Polymerase unless stated otherwise. Touchdown programmes are written as start-end temperatures over the stated number of cycles at -1 ℃ per cycle, followed by the final annealing temperature and extension time.

| **Fragment or reaction** | **Template** | **Annealing** | **Extension (72 °C)** |
|---|---|---|---|
| KSY1.v1 Part I (4,380 bp) | pAC4423 | 55 °C | 5 min |
| KSY1.v1 Part II (1,090 bp) | pAC4423 | 56 °C | 2 min |
| KSY1.v1 Part III (1,365 bp) | pAC3830 | 66 °C | 2 min |
| P2A-eGFP overlap extension (817 bp) | P2A + eGFP products | 60 °C | 1 min |

| | | | |
|---|---|---|---|
| KSY1.v1 backbone (6,730 bp) | KSY1.v1-myc | 60 °C | 3 min |
| KSY2 Part I (304 bp) | HO vector | 72 °C (68 °C with GC enhancer)x 30 cycles | 40 s |
| KSY2 Part II (4,627 bp) | HO vector | (65-55 °C) x 10 cycles,<br>then 58 °C x 20 cycles | 2 min |
| KSY2 Part III (1,195 bp) | pAG416GAL-EGFP | 72 °C (68 °C) | 40 s |
| KSY2 Part IV (94 bp) | Duplexed oligonucleotides | (69-59) °C x 10cycles,<br>then 68 °C x 20 cycles | 10 s |
| KSY2 Part V (528 bp) | HO vector | 72 °C x 10 cycles<br>(68 °C) x 20 cycles | 40 s |
| Stitch Part IV + Part I (371 bp) | Parts IV, I | 68 °C x 30 cycles | 30 s |
| Stitch (IV+I) + Part V (866 bp) | stitched product, Part V | 68 °C x 30 cycles | 1 min |
| *URA3* site-directed mutagenesis (1,159 bp) | Part III product | 58 °C x 30 cycles | 1 min |
| *CEN/ARS* | pAG416GAL-EGFP | 56 °C x 10 cycles,<br>64 °C x 20 cycles | 30 s |
| Flank 1 | HO vector | 56 °C x 10 cycles,<br>then 64 °C x 20 cycles | 30 s |
| *LEU2* marker | pAC4424 | 56 °C x 10 cycles,<br>then 70 °C x 20 cycles | 1 min 20 s |
| KSY1.v2 / v3 backbone | KSY1.v1 derivative | (65-55) °C x 10,<br>then 70 °C x 25 cycles | 4 min |
| MCP-Sir2 (2,102 bp) | pAJ591 | 71 °C x 30 cycles | 1 min |
| MCP backbone (7,541 bp) | KSY1-eGFP or KSY1-myc | (70-60) °C x 10, then 71 °C x 25 cycles | 4 min |
| Dead Sir2 | Johnson lab backbone | 55 °C x 10 cycles, then 68 °C x 20 cycles | 1 min |
| MS2 array (25x) | pAJ202 | (68-48) °C x 20 cycles,<br>then 70 °C x 20 cycles | 30 s |
| KSY2 backbone for MS2 insertion | KSY2 | (68-58) °C x 10,<br>then 66 °C x 25 cycles | 3 min 30 s |
| Integration junction PCR (870 bp) | Colony lysate | 60 °C (DreamTaq) x 30 cycles | 40 s |
| Integrated cassette PCR (3.7 kb) | Genomic DNA | (68-58) °C x 10 cycles,<br>then 68 °C x 20 cycles | 3 min, then 2 min 30 s |

| | | | |
|---|---|---|---|
| KSY1 colony screening | Colony lysate | 50 °C x 30 cycles | 1 min |
| KSY1.v2 / v3 colony screening (920 bp) | Colony lysate | (63-53) °C x 10 cycles, then 54 °C x 20 cycles | 1 min |
| KSY2 insert screening | Colony lysate | 55 °C x 30 cycles | 1 min |

### Supplementary Table S4. RNA binding protein domains and their respective amino acid sequences

| RNA binding protein (UniprotID) | Domain | Amino acid sequence (5’-3’) |
|---|---|---|
| Msx2-interacting protein (MINT/SHARP/SPEN) (Q96T58) | RRM1 | RHLWVGNLPENVREEKIIEHFKRYGRVESVKILPKRG<br>SEGGVAAFVDFVDIKSAQKAHNSVNKMGDRDLRTDY<br>NEP |
| | RRM3 | RTLFIGNLEKTTTYHDLRNIFQRFGEIVDIDIKKVNGVP<br>QYAFLQYCDIASVCKAIKKMDGEYLGNNRLKLGFGKS |
| | RRM4 | NCVWLDGLSSNVSDQYLTRHFCRYGPVVKVVFDRLK<br>GMALVLYNEIEYAQAAVKETKGRKIGGNKIKVDFANR |
| | RRM2-3 | FGIKVQNLPVRSTDTSLKDGLFHEFKKFGKVTSVQIH<br>GTSEERYGLVFFRQQEDQEKALTASKGKLFFGMQIEV<br>TAWIGPETESENEFRPLDERIDEFHPKATRTLFIGNLE<br>KTTTYHDLRNIFQRFGEIVDIDIKKVNGVPQYAFLQYC<br>DIASVCKAIKKMDGEYLGNNRLKLGFGKS |
| | RRM34Tandem | RTLFIGNLEKTTTYHDLRNIFQRFGEIVDIDIKKVNGVP<br>QYAFLQYCDIASVCKAIKKMDGEYLGNNRLKLGFGKS<br>NCVWLDGLSSNVSDQYLTRHFCRYGPVVKVVFDRLK<br>GMALVLYNEIEYAQAAVKETKGRKIGGNKIKVDFANR |
| Rbm15 (Q96T37) | RRM3 | TRLWVGGLGPWVPLAALAREFDRFGTIRTIDYRKGDS<br>WAYIQYESLDAAHAAWTHMRGFPLGGPDRRLRVDFA<br>DT |
| | RRM2-3 | KTLKISELGSQLSDEAVEDGLFHEFKRFGDVSVKISHL<br>SGSGSGDERVAFVNFRRPEDARAAKHARGRLVLYDR<br>PLKIEAVYVSRRRSRSPLDKDTYPPSASVVGASVGGH<br>RHPPGGGGGQRSLSPGGAALGYRDYRLQQLALGRL<br>PPPPPPPLPRDLERERDYPFYERVRPAYSLEPRVGA<br>GAGAAPFREVDEISPEDDQRAN |
| | RRM1-2-3 | KTLKISELGSQLSDEAVEDGLFHEFKRFGDVSVKISHL<br>SGSGSGDERVAFVNFRRPEDARAAKHARGRLVLYDR<br>PLKIEAVYVSRRRSRSPLDKDTYPPSASVVGASVGGH<br>RHPPGGGGGQRSLSPGGAALGYRDYRLQQLALGRL<br>PPPPPPPLPRDLERERDYPFYERVRPAYSLEPRVGA<br>GAGAAPFREVDEISPEDDQRANRTLFLGNLDITVTES<br>DLRRAFDRFGVITEVDIKRPSRGQTSTYGFLKFENLD<br>MSHRAKLAMSGKIIIRNPIKIGYGKATPTTRLWVGGLG<br>PWVPLAALAREFDRFGTIRTIDYRKGDSWAYIQYESL<br>DAAHAAWTHMRGFPLGGPDRRLRVDFADT |

| | | |
|---|---|---|
| Heterogeneous nuclear ribonucleoprotein K (HNRNPK) (P61978) | Full length | MVELRILLQSKNAGAVIGKGGKNIKALRTDYNASVSVP<br>DSSGPERILSISADIETIGEILKKIIPTLEEGLQLPSPTAT<br>SQLPLESDAVECLNYQHYKGSDFDCELRLLIHQSLAG<br>GIIGVKGAKIKELRENTQTTIKLFQECCPHSTDRVVLIG<br>GKPDRVVECIKIILDLISESPIKGRAQPYDPNFYDETYD<br>YGGFTMMFDDRRGRPVGFPMRGRGGFDRMPPGRG<br>GRPM |
| | KH1 | MVELRILLQSKNAGAVIGKGGKNIKALRTDYNASVSVP<br>DSSGPERILSISADIETIGEILKKI |
| | KH2 | DCELRLLIHQSLAGGIIGVKGAKIKELRENTQTTIKLFQ<br>ECCPHSTDRVVLIGGKPDRVVECIKII |
| | RGG | YGGFTMMFDDRRGRPVGFPMRGRGGFDRMPPGRG<br>GRPM |
| Heterogeneous nuclear ribonucleoprotein U (HNRNPU) (Q00839) | RGG | PPEKKQNTGSKKSNKNKSGKNQFNRGGGHRGRGG<br>FNMRGGNFRGGAPGNRGGYNRRGNMPQRGGG |
| | RGG/RG Extended | PPEKKQNTGSKKSNKNKSGKNQFNRGGGHRGRGG<br>FNMRGGNFRGGAPGNRGGYNRRGNMPQRGGGGG<br>GSGGIGYPYPRAPVFPGRGSYSNRGNYNRGGMPNR<br>GNYNQNFRGRGNNRGYKNQSQGYNQWQQGQFWG<br>QKPWSQHYHQGYY |
| ELAV like protein 1 (ELAV1) (Q15717) | Full length | MSNGYEDHMAEDCRGDIGRTNLIVNYLPQNMTQDELRSLFS<br>SIGEVESAKLIRDKVAGHSLGYGFVNYVTAKDAERAINTLNGL<br>RLQSKTIKVSYARPSSEVIKDANLYISGLPRTMTQKDVEDMF<br>SRFGRIINSRVLVDQTTGLSRGVAFIRFDKRSEAEEAITSFNG<br>HKPPGSSEPITVKFAANPNQNKNVALLSQLYHSPARRFGGP<br>VHHQAQRFRFSPMGVDHMSGLSGVNVPGNASSGWCIFIYN<br>LGQDADEGILWQMFGPFGAVTNVKVIRDFNTNKCKGFGFVT<br>MTNYEEAAMAIASLNGYRLGDKILQVSFKTNKSHK |
| Polypyrimidine tract-binding protein 1 (PTBP1) (P26599) | RRM1 | RVIHIRKLPIDVTEGEVISLGLPFGKVTNLLMLKGKNQA<br>FIEMNTEEAANTMVNYYTSVTPVLRGQPIYIQFSNHK<br>ELKTDSSPN |
| | RRM2 | LRIIVENLFYPVTLDVLHQIFSKFGTVLKIITFTKNNQFQ<br>ALLQYADPVSAQHAKLSLDGQNIYNACCTLRIDFSKL |
| | RRM3 | SVLLVSNLNPERVTPQSLFILFGVYGDVQRVKILFNKK<br>ENALVQMADGNQAQLAMSHLNGHKLHGKPIRITLSK<br>H |
| | RRM4 | ATLHLSNIPPSVSEEDLKVLFSSNGGVVKGFKFFQKD<br>RKMALIQMGSVEEAVQALIDLHNHDLGENHHLRVSFS<br>KS |
| TAR DNA-binding protein 43 (TDP-43) (Q13148) | RRM1 | SDLIVLGLPWKTTEQDLKEYFSTFGEVLMVQVKKDLK<br>TGHSKGFGFVRFTEYETQVKVMSQRHMIDGRWCDC<br>KLPNSKQSQDEPLRSRKVFVGRCTE |
| | RRM2 | RKVFVGRCTEDMTEDELREFFSQYGDVMDVFIPKPF<br>RAFAFVTFADDQIAQSLCGEDLIIKGISVHISNAEP |
| MCP | N/A | MASNFTQFVLVDNGGTGDVTVAPSNFANGIAEWISSN<br>SRSQAYKVTCSVRQSSAQNRKYTIKVEVPKGAWRSY<br>LNMELTIPIFATNSDCELIVKAMQGLLKDGNPIPSAIAA<br>NSGIY |

### Appendix 1.

**Sequences of effector proteins (Sir2 and catalytically dead Sir2).** The mutation has been highlighted red (H364Y) in catalytically inactive Sir2.

```
>SIR2_YEAST NAD-dependent histone deacetylase (P06700)
MTIPHMKYAVSKTSENKVSNTVSPTQDKDAIRKQPDDIINNDEPSHKKIKVAQPDSLRETNTTDPLGHTKAALGEVASM
ELKPTNDMDPLAVSAASVVSMSNDVLKPETPKGPIIISKNPSNGIFYGPSFTKRESLNARMFLKYYGAHKFLDTYLPED
LNSLYIYYLIKLLGFEVKDQALIGTINSIVHINSQERVQDLGSAISVTNVEDPLAKKQTVRLIKDLQRAINKVLCTRLR
LSNFFTIDHFIQKLHTARKILVLTGAGVSTSLGIPDFRSSEGFYSKIKHLGLDDPQDVFNYNIFMHDPSVFYNIANMVL
PPEKIYSPLHSFIKMLQMKGKLLRNYTQNIDNLESYAGISTDKLVQCHGSFATATCVTCHWNLPGERIFNKIRNLELPL
CPYCYKKRREYFPEGYNNKVGVAASQGSMSERPPYILNSYGVLKPDITFFGEALPNKFHKSIREDILECDLLICIGTSL
KVAPVSEIVNMVPSHVPQVLINRDPVKHAEFDLSLLGYCDDIAAMVAQKCGWTIPHKKWNDLKNKNFKCQEKDKGVYVV
TSDEHPKTL
```

```
>Catalytically dead SIR2
TIPHMKYAVSKTSENKVSNTVSPTQDKDAIRKQPDDIINNDEPSHKKIKVAQPDSLRETNTTDPLGHTKAALGEVASME
LKPTNDMDPLAVSAASVVSMSNDVLKPETPKGPIIISKNPSNGIFYGPSFTKRESLNARMFLKYYGAHKFLDTYLPEDL
NSLYIYYLIKLLGFEVKDQALIGTINSIVHINSQERVQDLGSAISVTNVEDPLAKKQTVRLIKDLQRAINKVLCTRLRL
SNFFTIDHFIQKLHTARKILVLTGAGVSTSLGIPDFRSSEGFYSKIKHLGLDDPQDVFNYNIFMHDPSVFYNIANMVLP
PEKIYSPLHSFIKMLQMKGKLLRNYTQNIDNLESYAGISTDKLVQCYGSFATATCVTCHWNLPGERIFNKIRNLELPLC
PYCYKKRREYFPEGYNNKVGVAASQGSMSERPPYILNSYGVLKPDITFFGEALPNKFHKSIREDILECDLLICIGTSLK
VAPVSEIVNMVPSHVPQVLINRDPVKHAEFDLSLLGYCDDIAAMVAQKCGWTIPHKKWNDLKNKNFKCQEKDKGVYVVT
SDEHPKTL
```

### Appendix 2.

**Sequences of RNA used for lncRNA array assembly.** For *XIST* 4x Repeat A/B/E, uppercase letters represent the *XIST* repeat motif sequences while lowercase letters are the Golden Gate assembly scars.

```
>25x MS2 nascent RNA
ggatccccggcgtacaccatcagggtacgagctagcccatggcgtacaccatcagggtacgactagtgattctcgtaca
ccatcagggtacggaattctctagagccgtacaccatcagggtacgagctagcccatggcgtacaccatcagggtacga
ccggtgatcaccggcgtacaccatcagggtacgagctagcccatggcgtacaccatcagggtacgactagtgattctcg
tacaccatcagggtacggaattctctagagccgtacaccatcagggtacgagctagcccatggcgtacaccatcagggt
acgaccggtgtacaacgcgtccggcgtacaccatcagggtacgagctagcccatggcgtacaccatcagggtacgacta
gtgattctcgtacaccatcagggtacggaattctctagagccgtacaccatcagggtacgagctagcccatggcgtaca
ccatcagggtacgaccggagatctacatgtccggcgtacaccatcagggtacgagctagcccatggcgtacaccatcag
ggtacgactagtgattctcgtacaccatcagggtacggaattctctagagccgtacaccatcagggtacgagctagccc
atggcgtacaccatcagggtacgaccggccgcggccggcgtacaccatcagggtacgagctagcccatggcgtacacca
tcagggtacgactagtgattctcgtacaccatcagggtacggaattctctagagccgtacaccatcagggtacgagcta
gcccatggcgtacaccatcagggtacgaccggacatgtggatcc
```

```
>XIST 4x Repeat A
ggagTTTTATTTTCTTTGCCCATCGGGGCCGCGGATACCTGCTTTTATAAtctgTTTTATTTTCTTTGCCCATCGGGGC
CGCGGATACCTGCTTTTATAAccatTTTTATTTTCTTTGCCCATCGGGGCCGCGGATACCTGCTTTTATAAgcccTTTT
ATTTTCTTTGCCCATCGGGGCCGCGGATACCTGCTTTTATAA
```

```
>XIST 4x Repeat B
ggagTAGTCTAGCCCCAGCCCTACTCCCACCCGGCCCCAGCCCTGCCCCAGGCCCAtctgTAGTCTAGCCCCAGCCCTA
CTCCCACCCGGCCCCAGCCCTGCCCCAGGCCCAccatTAGTCTAGCCCCAGCCCTACTCCCACCCGGCCCCAGCCCTGC
CCCAGGCCCAgcccTAGTCTAGCCCCAGCCCTACTCCCACCCGGCCCCAGCCCTGCCCCAGGCCCA

>XIST 4x Repeat E
ggagAGTTGGATGGAAGTCTCAAGGCTTGAGTTAGAAGTCTTAAGACCTGGGACAGGACACATGtctgAGTTGGATGGA
AGTCTCAAGGCTTGAGTTAGAAGTCTTAAGACCTGGGACAGGACACATGccatAGTTGGATGGAAGTCTCAAGGCTTGA
GTTAGAAGTCTTAAGACCTGGGACAGGACACATGgcccAGTTGGATGGAAGTCTCAAGGCTTGAGTTAGAAGTCTTAAG
ACCTGGGACAGGACACATG
```
